# Human iPSC-derived cardiomyocytes and cardiac organoids uncover distinct mitochondrial pathologies in PPA2 deficiency

**DOI:** 10.64898/2026.12.10.772899

**Authors:** Olivia Sniezek-Carney, Shouye Zhu, Ashwini Patil, Wei Chen, Gregory Newby, Anne Hamacher-Brady, Hilary J Vernon

## Abstract

Mitochondrial pyrophosphatase deficiency is a rare, autosomal-recessive mitochondrial disorder caused by pathogenic variants in inorganic pyrophosphatase 2 (*PPA2*), which leads to abnormal pyrophosphate metabolism in the mitochondrial matrix. Although *PPA2* is ubiquitously expressed, PPA2-deficiency involves a complex combination of tissue specific phenotypes, often predominantly affecting the heart and causing sudden cardiac failure in children and adolescents. To investigate the cellular consequences of PPA2 deficiency, we established the first isogenic human iPSC models harboring pathogenic PPA2 variants and differentiated them into 2D cardiomyocytes (CMs) and 3D cardiac organoids (COs) to interrogate mitochondrial phenotypes in these cardiac models. In PPA2-deficient iPSCs, we demonstrated that pathogenic variants M114V and I168T significantly alter *PPA2* gene expression and protein abundance, and are associated with elevated cellular pyrophosphate levels. We further characterized mitochondrial phenotypes associated with PPA2 deficiency, showing a trend toward reduced mtDNA content, alterations in mitochondrial transcripts and proteins, and changes in mitochondrial fission and fusion gene expression and fission protein abundance. In 2D CMs and 3D COs, we extended these analyses and noticed differences between these models in mitochondrial transcript abundance and fission and fusion gene expression. We performed RNA-sequencing on PPA2 deficient COs and identified broad transcriptional remodeling in both homozygous lines. We also validated expression changes in selected genes of particular interest in PPA2-deficient cardiac organoids, including genes encoding cardiac potassium channels, sarcomeric proteins, collagens, and cardiac developmental regulators. Remarkably, iPSCs harboring different PPA2 variants gave rise to cardiomyocytes and cardiac organoids that differed in their molecular phenotypes underscoring the potential importance of genotype–phenotype relationships in PPA2 deficiency. Taken together, our results have implications for understanding the cardiac manifestations of PPA2-deficiency and provide a foundation for future mechanistic and therapeutic studies. Moreover, our results support investigation of non-cardiomyocyte contributions to the cardiac manifestations of PPA2 deficiency and highlight an emerging significance of genotype-phenotype correlations in the disease.

## Introduction

Mitochondrial pyrophosphatase deficiency is a rare, autosomal-recessive mitochondrial disorder caused by pathogenic variants in inorganic pyrophosphatase 2 (*PPA2*) (MIM #609988) (1–3). The estimated prevalence of PPA2 deficiency is approximately 1/190,000, though there is substantial variability across ancestries (4). Patients with PPA2-deficiency show a range of severity in cardiac symptoms, with a bimodal expression of disease presenting in two age groups: infants and children under 2 years of age, and adolescents and adults (2, 3, 5, 6). PPA2-deficiency can manifest as infantile sudden cardiac failure (MIM #617222) or alcohol induced sudden cardiac failure (MIM #617223), whereby infants and young children may present with cardiomyopathy or sudden cardiac failure in the setting of an intercurrent illness, and older patients typically present with cardiac failure after the consumption of small amounts of ethanol (1–3, 5, 6). The infantile and adolescent presentations cannot be explained solely by specific variants in the *PPA2* gene, as both phenotypes have been observed within a single family. Outside of acute episodes, patients may be asymptomatic (1), although additional phenotypes have been reported in affected individuals, including myalgia, myopathy, cardiac fibrosis, and neuropathy, with more severe symptoms including seizures, lactic acidosis, cardiac arrhythmia, heart failure, and death within days of birth (1, 7–17). Currently, clinical management is symptomatic and focused on standard of care therapies for cardiac dysfunction, such as placement of implantable cardiac defibrillators, but does not correct the underlying PPA2 defect, and disease morbidity and mortality remain high. Although the first patients with PPA2-deficiency were reported in 2016 (1), the mechanisms connecting PPA2 deficiency to cardiac dysfunction remain poorly understood.

PPA2 is a ubiquitously expressed, nuclear encoded, mitochondrial enzyme responsible for hydrolyzing inorganic pyrophosphate (PPi), which is generated through DNA and RNA synthesis, activation of fatty acids and amino acids, and other reactions, into orthophosphate (Pi) (1, 18). PPA2, localized to the mitochondrial matrix, is a 334-amino-acid protein which is approximately 60% identical to the human cytosolic pyrophosphatase (PPA1) (18). Earlier biochemical studies identified mitochondrial pyrophosphatase activity with the mitochondrial inner membrane and have suggested that PPA2 may bind to a yet uncharacterized inner mitochondrial membrane protein (19–23).

In addition to its established role in regulating mitochondrial pyrophosphate metabolism, PPA2 has recently been implicated in mitochondrial biogenesis, fission, mtDNA maintenance, and mitochondrial quality control mechanisms (MQC) in experimental cell models (24). PPA2 overexpression has been reported to increase mitochondrial content under basal conditions and promote mitophagy following CCCP-induced mitochondrial depolarization (24). Variants disrupting PPA2’s pyrophosphatase activity also seemingly impair its association with fission and mitophagy pathways (24). Though the pyrophosphatase activity of PPA2 is well-defined, emerging research continues to shed light on the pleiotropic effects of PPA2 on mitochondrial function and downstream cellular consequences. The expanding repertoire of PPA2’s roles highlight the need for investigations into additional aspects of mitochondrial dysfunction in PPA2-related disease states, with a focus on both long-term and acute effects.

The mechanisms by which abnormal mitochondrial pyrophosphate (PPi) metabolism contributes to the cardiac manifestations of PPA2 deficiency remains poorly understood, in part due to the limited availability of relevant experimental models. Previous investigations in patient fibroblasts have highlighted that the PPi hydrolytic activity of PPA2 was significantly reduced in mitochondria isolated from cells from affected individuals (1), while a separate study reported reduced citrate synthase activity, and reduced complex III and IV activities, suggesting a possible reduction in mitochondrial content (8). In addition, yeast models of PPA2 deficiency demonstrated cell populations lacking mitochondrial DNA, significant loss of electrical potential across the inner mitochondrial membrane, and reduced respiration and ATP synthesis, possibly due to defective adenine nucleotide exchange across the mitochondrial membrane (8). Further, exceptionally high PPi concentrations could serve as a competitive inhibitor to the mitochondrial ADP/ATP translocase (8), highlighting a need to better understand both the pleiotropic roles of PPA2 and the potential secondary abnormalities caused by excess PPi. However, respiratory phenotypes in patient fibroblasts have not been uniform, with Kennedy et al. reporting preserved basal respiration and increased maximal respiratory capacity in different patient samples (1).

There are currently no human cell models with which to study the disease pathophysiology of PPA2-deficiency in a cardiac-specific manner. Here, we established the first isogenic human iPSC models of PPA2-deficiency harboring pathogenic variants identified in affected individuals. We differentiated cells into both 2D-cardiomyocytes and 3D-cardiac organoids to investigate mitochondrial phenotypes in cardiac models of PPA2-deficiency. We characterized two PPA2 pathogenic variants and observed associated changes in PPA2 gene expression, protein abundance, and cellular PPi levels, and identified important mechanisms of cell type-specific mitochondrial dysfunction including differences in mitochondrial gene expression, native OXPHOS complex profiles, mitochondrial organization, and expression of mitochondrial dynamics regulators. Further, we evaluated global transcriptional changes in PPA2-deficient cardiac organoids and identified both overlapping and distinct transcriptional changes across the PPA2 variant models. We also validated expression changes in selected genes of particular interest in PPA2-deficient cardiac organoids, including genes encoding cardiac potassium channels, sarcomeric proteins, collagen extra cellular matrix components, and cardiac developmental regulators. Remarkably, iPSCs harboring different PPA2 variants gave rise to cardiomyocytes and cardiac organoids that differed in molecular phenotypes, underscoring the potential importance of genotype–phenotype relationships in PPA2 deficiency. Altogether, our findings suggest that PPA2-deficiency has diverse effects on cardiomyocyte mitochondrial function, and further investigations will continue to shed light on cardiac-specific therapeutic approaches and help define genotype-metabolism-phenotype correlations in the disease.

## Results

### Generation and phenotyping of novel PPA2-deficient iPSC models

We generated novel PPA2-deficient induced pluripotent stem cells (iPSCs) using CRISPR base editing in an isogenic wildtype (WT) male iPSC line. Two sgRNAs targeting exons 5 and 6 of the PPA2 gene were designed to generate the following edits in *PPA2*: M114V and I168T (Fig. S1A). These variants in *PPA2* have been found in affected individuals in both homozygosity and compound heterozygosity, represent conserved regions in *PPA2* (2), and previous measurements of enzymatic activity by Guimier et al., demonstrated purified recombinant M114V and I168T PPA2 harbor significantly reduced enzymatic activity at 37° C of approximately 15% and 25% of WT, respectively (2).

We generated and isolated one heterozygous clone and three homozygous clones each for the I168T and M114V lines. Confirmation of the genotype of each line was performed by PCR and Sanger sequencing (Fig. S1B-C). We evaluated PPA2-related measures in two undifferentiated (UD) homozygous iPSC clones and their heterozygous counterparts (Fig. S2, Fig. S3). Given the comparable PPA2-related measures between clones within each line, subsequent experiments were performed using one representative clone per line.

We assessed *PPA2* gene expression by quantitative real-time PCR using primers tiling along exons 5-7 of the *PPA2* cDNA (Fig. S2 A-E) and averaged the expression of the PPA2 transcript abundance across each primer pair tested. Both the I168T homozygous clones (I168T +/+) and the M114V homozygous clones (M114V +/+) had significantly reduced *PPA2* gene expression, approximately 50% of wildtype levels (Fig. 1A). The heterozygous lines, I168T +/- and M114V +/-, also showed a significant reduction in *PPA2* expression to varying degrees (Fig. 1A).

**Fig. 1.**
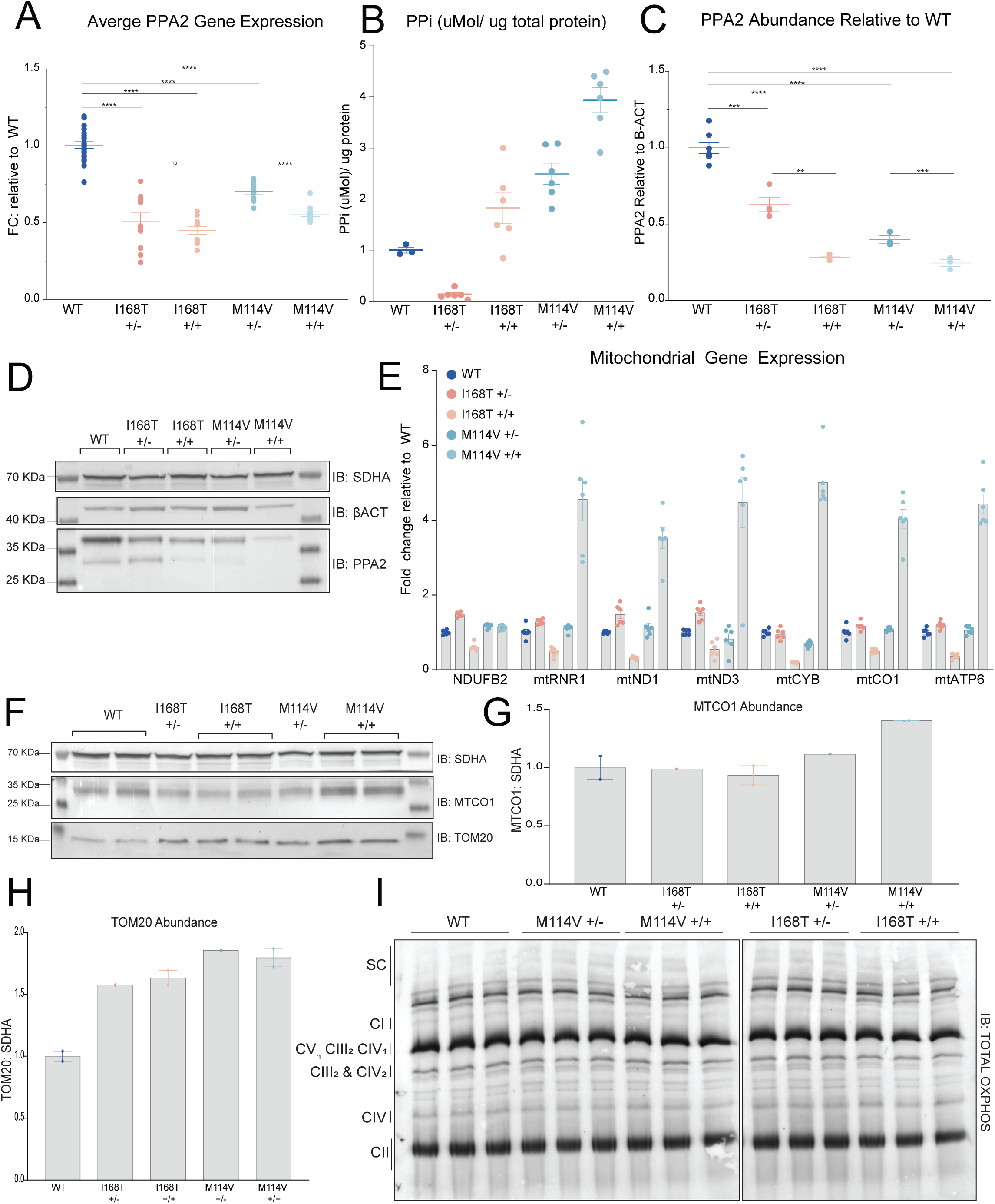
PPA2-deficient iPSC phenotyping and mitochondrial evaluations. (A) qRT-PCR of mRNA extracted from undifferentiated (UD) WT and PPA2-deficient iPSCs, averaging expression from primers tiling along exons 5-7 of the PPA2 cDNA. (B) 1×10^6 cells were lysed and PPi levels were evaluated using PPiLight assay, PPi levels represent PPi in uMol/ug of total protein and are plotted relative to WT levels. (C) PPA2 was normalized to β-ACTIN and plotted relative to WT. (D) Whole cell lysates (60 µg) were immunoblotted for PPA2, SDHA, and β-ACTIN. (E) qRT-PCR of mRNA extracted from UD WT and PPA2-deficient iPSCs assessing the indicated nuclear and mitochondrially encoded transcripts. (F) Whole cell lysates (60 µg) were immunoblotted for, MTCO1, TOM20, and SDHA. The abundance of immunoblotted (G) MTCO1 and (H) TOM20 was measured, normalized SDHA as loading control, and plotted relative to WT levels. (I) Lysates from 1×106 cells were resolved using blue native poly acrylamide gel electrophoresis (Blue Native-PAGE) and immunoblotting was performed to assess total OXPHOS assembly. Significant differences are indicated; *≤0.05, **≤0.005, ***≤0.0005, and ****≤0.00005.

We evaluated PPA2 activity by measuring the accumulation of PPi levels in each line and discovered increases in PPi levels in both I168T +/+ and M114V +/+ lines, at ∼2 to 4 times the levels of wildtype cells (Fig. 1B). Commensurate with the reduction in *PPA2* expression, each line demonstrated a marked reduction in PPA2 abundance via western blotting, with heterozygous lines I168T +/- and M114V +/- having approximately 50% residual protein, and I168T +/+ and M114V +/+ homozygous lines having approximately 25% or less residual protein (Fig. 1C-D). Taken together, our iPSC models recapitulate key biochemical features of PPA2 deficiency, including reduced PPA2 protein abundance and elevated cellular PPi in the homozygous lines, supporting their use to investigate disease-associated cellular phenotypes.

### Evaluating mitochondrial phenotypes in PPA2-deficient iPSCs

We assessed mitochondrial gene expression via qRT-PCR and uncovered distinct expression profiles across the PPA2 variant lines. Whereas I168T +/+ iPSCs showed a significant decrease in expression of nuclear and mt-DNA encoded respiratory chain components (*NDUFB2, mtND1, mtND3, mtCYB, mtCO1,* and *mtATP6*) and mitochondrial rRNA (*mtRNR1*), the M114V +/+ iPSCs demonstrated a significant increase in mt-DNA encoded gene expression (Fig. 1E). The M114V +/+ iPSCs also had increased expression of MTCO1 protein (Fig. 1F-G). SDHA, a nuclear encoded component in mitochondrial complex II, was unchanged (Fig. 1F). Conversely, all lines demonstrated an increase in outer mitochondrial membrane protein TOM20 (Fig. 1F-H), which is a component of the import machinery for nuclear-encoded proteins into the mitochondria. Taken together, alterations in mitochondrial gene expression and protein abundance demonstrate genotype-specific responses that converge on mitochondrial dysfunction across the PPA2-deficient iPSC lines.

A reduction of mitochondrial respiratory chain enzymes and activities in fibroblasts has been reported in a variety of patients (1, 8). Thus, we characterized OXPHOS complex assembly profiles via blue native polyacrylamide gel electrophoresis (Blue Native PAGE) and immunoblotted for complexes I, II, III, IV, and V in combination (Total OXPHOS). All iPSCs lines showed similar assembly patterns, with only subtle alterations in super complex bands present in the I168T +/+ line (Fig. 1I). Given that iPSCs are more reliant on glycolysis than OXPHOS for energy production, differences in OXPHOS complex organization may become more apparent following cardiac differentiation (25).

### PPA2-deficient iPSCs show altered expression and abundance of mitochondrial fission regulators

PPA2 has recently been implicated in mediating mitochondrial biogenesis, fission, mtDNA maintenance, and mitochondrial quality control mechanisms (24). To this end, we measured relative mtDNA abundance, linked to PPA2-MQC pathways, which revealed a trend towards decreased mtDNA content in all PPA2-deficient iPSC lines of approximately 20-30% (Fig. 2A). To evaluate whether PPA2 deficiency alters expression of mitochondrial dynamics regulators, we evaluated the expression of fission, fusion, and biogenesis genes via qRT-PCR (Fig. 2B). The I168T +/+ genotypes showed substantial reductions in fission and fusion gene expression, while M114V +/+ lines showed more modest and gene-dependent changes. We followed up potential consequences of the disturbed gene-expression of fission-related pathways identified in UD iPSCs by immunoblotting for proteins implicated in PPA2-mediated mitochondrial quality control including fission proteins, DRP1 and MFF, along with nuclear encoded mitochondrial complex IV component, COX-IV (Fig. 2C) (24). PPA2-deficient iPSCs homozygous for I168T and M114V showed a striking loss of DRP1 and MFF fission proteins (Fig. 2C-F), which participate in mitochondrial fission signaling linked to PPA2 to encourage upregulation of mtDNA content and promotion of mitochondrial fission at the midzone region (24). While DRP1 and MFF abundance was reduced, other mitochondrial components, such as COX-IV, were less affected, and only M114V genotypes showed slightly reduced COX-IV (Fig. 2C&F). Taken together, these data link PPA2 deficiency to altered expression and abundance of key mitochondrial fission regulators in undifferentiated iPSCs.

**Fig. 2.**
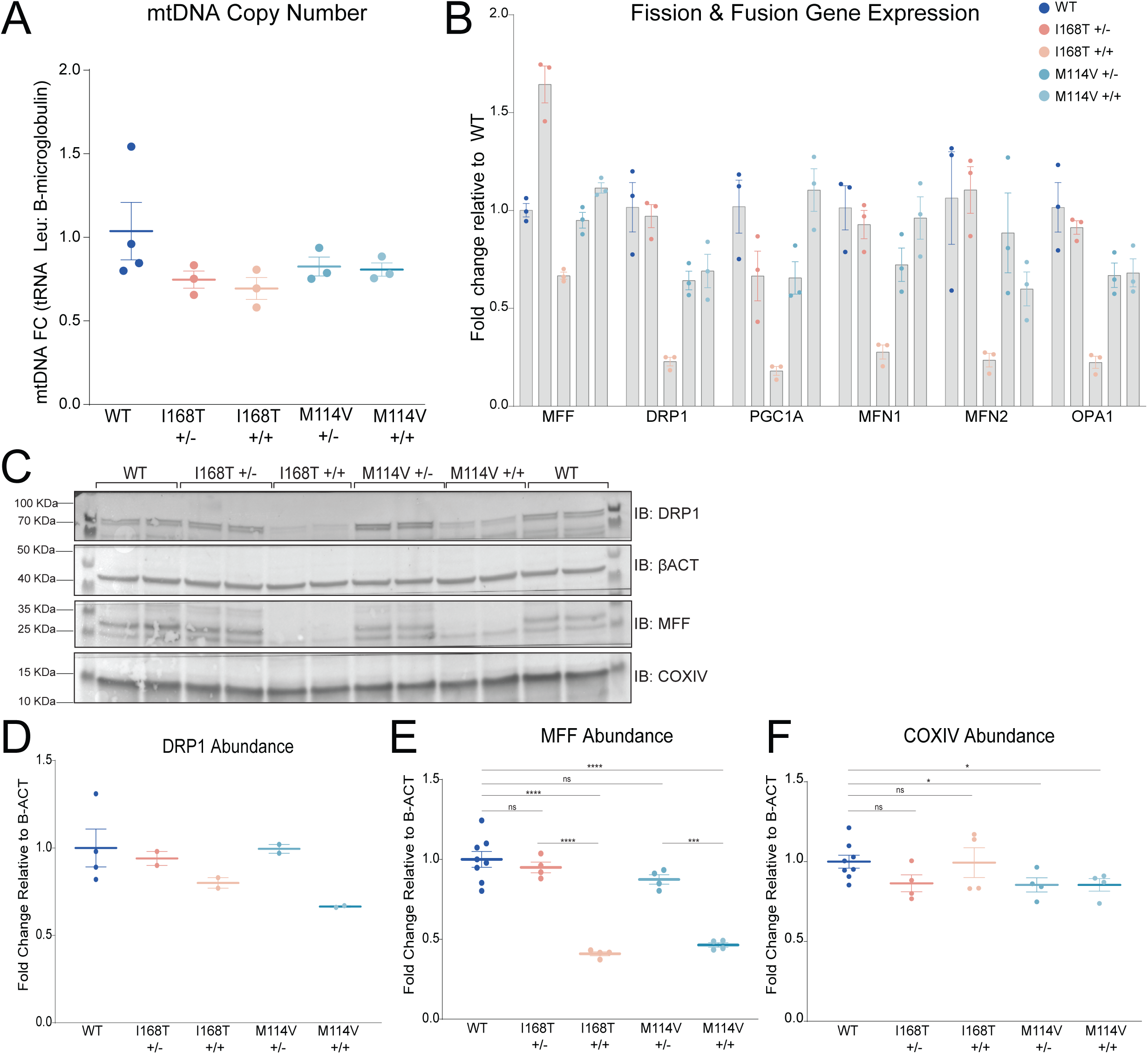
PPA2-deficient iPSCs show substantial dysregulation in mitochondrial fission pathways. (A) mtDNA copy number assessment via qRT-PCR of gDNA extracted from UD WT and PPA2-deficient iPSCs, measuring mt-tRNA leucine relative to control β-microglobulin, and plotted relative to WT. (B) qRT-PCR of mRNA extracted from UD WT and PPA2-deficient iPSCs assessing the indicated fission related transcripts. (C) Whole cell lysates (60 µg) were immunoblotted for DRP1, MFF, COX-IV, and β-ACTIN as loading control. The abundance of immunoblotted (D) DRP1 (E) MFF and (F) COXIV was measured, normalized to β-ACTIN, and plotted relative to WT. Significant differences are indicated; *≤0.05, **≤0.005, ***≤0.0005, and ****≤0.00005.

### Differentiation of PPA2-deficient iPSCs into clinically relevant cell types

PPA2-deficiency harbors significant morbidity and mortality through its effects on cardiac function, often resulting in sudden cardiac arrest (1, 8). To evaluate cardiac-specific phenotypes in PPA2-deficiency, we differentiated each iPSC line (WT, I168T +/- and M114V +/- heterozygotes, and I168T +/+ and M114V +/+ homozygotes) into 2D cardiomyocytes (CMs), and 3D cardiac organoids (COs). In 2D CMs we demonstrated the expression of cardiac specific markers troponin T (TNNT2) and gap junction protein 1 (GJA1), alongside ventricular myocyte marker myosin light chain (MYL2) and atrial myocyte marker myosin light chain 7 (MYL7), as well as other cell type markers, cardiac fibroblast vimentin, and endothelial cell VE-cadherin (VE-CAD) (Fig. S4A). The same panel of markers was evaluated in COs to assess cardiac differentiation, along with transcripts encoding subunits from three cardiac ion channels NAV 1.5, CaV1.2, and hERG (Fig. S4C). In 2D CM cultures, we additionally stained for the presence of cardiac troponin T and alpha-actinin to confirm differentiation (Fig. S4B). We evaluated organoids for size and demonstrated no significant differences in size across genotypes (Fig. S4D-E). We additionally confirmed elevations of basal PPi in I168T +/+ and M114V +/+ homozygous COs (Fig. S5A).

### PPA2-deficient iPSC CMs have altered mitochondrial organization and expression of mitochondrial regulators

We followed up potential consequences of the changes in mitochondrial dynamics regulators identified in UD iPSCs by examining mitochondrial morphology in differentiated WT and PPA2-deficient CMs via immunofluorescence staining of the outer mitochondrial membrane marker TOM20 (Fig. S6 A). Compared to WT CMs, mitochondrial networks in PPA2-deficient CMs appeared to display a more condensed morphology, with less branched mitochondrial networks (Fig. S6A).

To evaluate whether the expression changes observed in UD iPSCs extend to cardiomyocytes and cardiac organoids, we evaluated the expression of associated genes via qRT-PCR. PPA2-deficient cardiomyocytes I168T +/+ and M114V +/+ had generally increased expression of both fission and fusion genes (*MFF, DRP1, MFN1, MFN2*, and *OPA1*), as well as increased expression of *PGC1α*, the master transcriptional coactivator involved in mitochondrial biogenesis (Fig. 3A). Heterozygous CMs I168T +/- and M114V +/- also demonstrated an increase in these transcripts (Fig. 3A). Strikingly, all PPA2-deficient cardiomyocytes also demonstrated profound upregulation of mitochondrially encoded transcripts such as *mtND1, mtND3, mtCYB, mtCO1,* and *mtATP6* (Fig. 3B). Mitochondrially encoded 12S ribosomal RNA (*mtRNR1*) was also significantly increased across all PPA2-deficient CMs (Fig. 3B). Because PGC1α coactivates NRF1/2, which in turn induce TFAM and the mtDNA transcription and replication machinery, a single PGC1α-driven program could account for both the nuclear-encoded biogenesis, fission and fusion transcripts and the mitochondrially encoded transcripts (26).

**Fig. 3.**
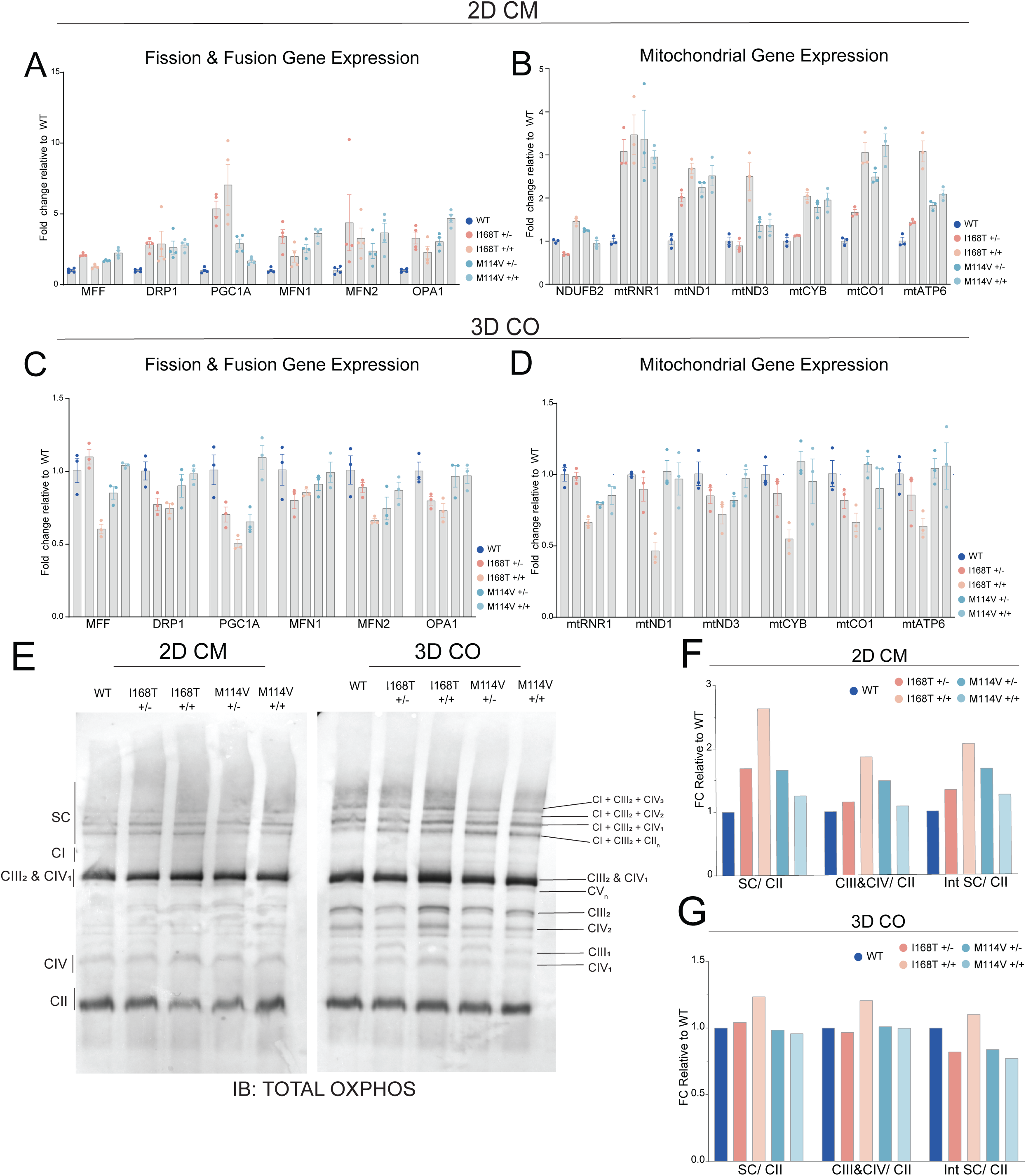
PPA2-deficient cardiomyocytes and cardiac organoids have defects in regulating mitochondrial pathways. qRT-PCR of mRNA from WT and PPA2-deficient cardiomyocytes (CMs) assessing the indicated (A) fission and fusion and (B) mitochondrial transcripts. qRT-PCR of mRNA extracted from WT and PPA2-deficient cardiac organoids (COs) assessing the indicated (C) fission and fusion and (D) mitochondrial transcripts. (E) 1×106 cells were resolved using blue native poly acrylamide gel electrophoresis (Blue Native-PAGE) and immunoblotting was performed to assess total OXPHOS assembly. Indicated complexes in (F) 2D CMs and (G) 3D COs were measured, normalized to CII as loading control, and plotted relative to WT levels.

We subsequently evaluated these gene-expression profiles in COs and discovered different trends, with PPA2-deficient I168T +/+ COs having a broad reduction in expression of both fission and fusion genes (*MFF, DRP1, MFN1, MFN2*, and *OPA1*), as well as *PGC1α* (Fig. 3C), whereas M114V +/+ COs had expression more similar to WT. In addition, I168T +/+ COs also harbored profound decreases of mitochondrially encoded transcripts such as *mtND1, mtND3, mtCYB, mtCO1,* and *mtATP6* (Fig. 3D), which were, again, more pronounced in I168T +/+ than in M114V +/+ COs. Disruptions to mtDNA integrity can decrease mtDNA transcription level and copy number, as well as increase mtDNA damage, which results in mitochondrial dysfunction and myocardial injury at baseline (27, 28). Because COs comprise cardiomyocytes, cardiac fibroblasts and endothelial cells (29), the divergent results compared to CMs may reflect differences in cellular composition and/or maturation (27, 28).

### Characterization of oxidative phosphorylation (OXPHOS) complex assembly profiles in PPA2-deficient CMs and COs

As previously mentioned, alterations in mitochondrial respiratory chain enzymes and their activities have been reported in a variety of PPA2 patient fibroblasts (1, 8). In addition, because PPA2 is implicated in PPi metabolism and MQC, we hypothesized that a state of altered mitochondrial metabolism could affect the organization and function of mitochondrial respiratory chain complexes (30). Thus, we characterized OXPHOS complex assembly via Blue Native PAGE and immunoblotted for complexes I, II, III, IV, and V in combination in PPA2-deficient CMs and COs. PPA2-deficient M114V and I168T +/+ CMs showed increases in supercomplex and intermediate complex assembly, and I168T +/+ COs had increased abundance of many supercomplexes and intermediate super complexes (Fig. 3E-G). Because respiratory capacity and substrate preference differ across tissues, the fact that these changes are more pronounced in CMs and COs than in UDs aligns with previous reports that all respiratory complexes except CII are more abundant in the energy-demanding heart (30).

We observed distinct respiratory chain assembly profiles in CMs vs COs. Despite abundance changes in the homozygous PPA2 lines, differential assembly patterns were conserved across genotypes (Fig. 3E). COs showed an overall increased abundance of intermediate super complexes compared to CMs. The differences in complex abundance between PPA2-deficient CMs and COs, may reflect differences in maturation and contributions from other cell types, such as cardiac endothelial cells and cardiac fibroblasts, which are more prevalent in COs than in 2D CMs. These findings reveal distinct OXPHOS complex profiles across undifferentiated and cardiac models of PPA2 deficiency.

### Identification of dysregulated pathways in PPA2-deficient cardiac organoids

To further characterize the cellular transcriptional changes associated with PPA2 deficiency we performed RNAseq (n=3 biological replicates per genotype) on WT and PPA2-deficient COs (I168T +/- and M114V +/- heterozygotes, and I168T +/+ and M114V +/+ homozygotes). Principal components analysis (PCA) and sample-to-sample correlation analysis demonstrated that I168T +/+ COs have a substantially different expression profile compared to other genotypes (Fig. 4A, 4B). We performed functional enrichment analysis of upregulated and downregulated differentially expressed genes (DEGs) separately for each comparison using GO biological processes (BP), GO cellular component (CC), GO molecular function (MF), Kyoto Encyclopedia of Genes and Genomes (KEGG) pathways (Fig. 4C). KEGG Gene Set Enrichment Analysis (GSEA) was performed using all tested genes ranked by log₂ fold change (Fig. S7A). The PPA2-deficient COs showed extensive transcriptional changes, with enrichment of gene sets related to cardiac muscle tissue development and heart contraction (GO BP), extracellular matrix and contractile muscle fibers (GO CC), extracellular matrix structural components and signaling receptor activator activities (GO MF), muscle cell cytoskeleton and calcium signaling (KEGG), and TGF-β signaling (GSEA), among many others (Fig. 4C, Fig. S7A).

**Fig. 4.**
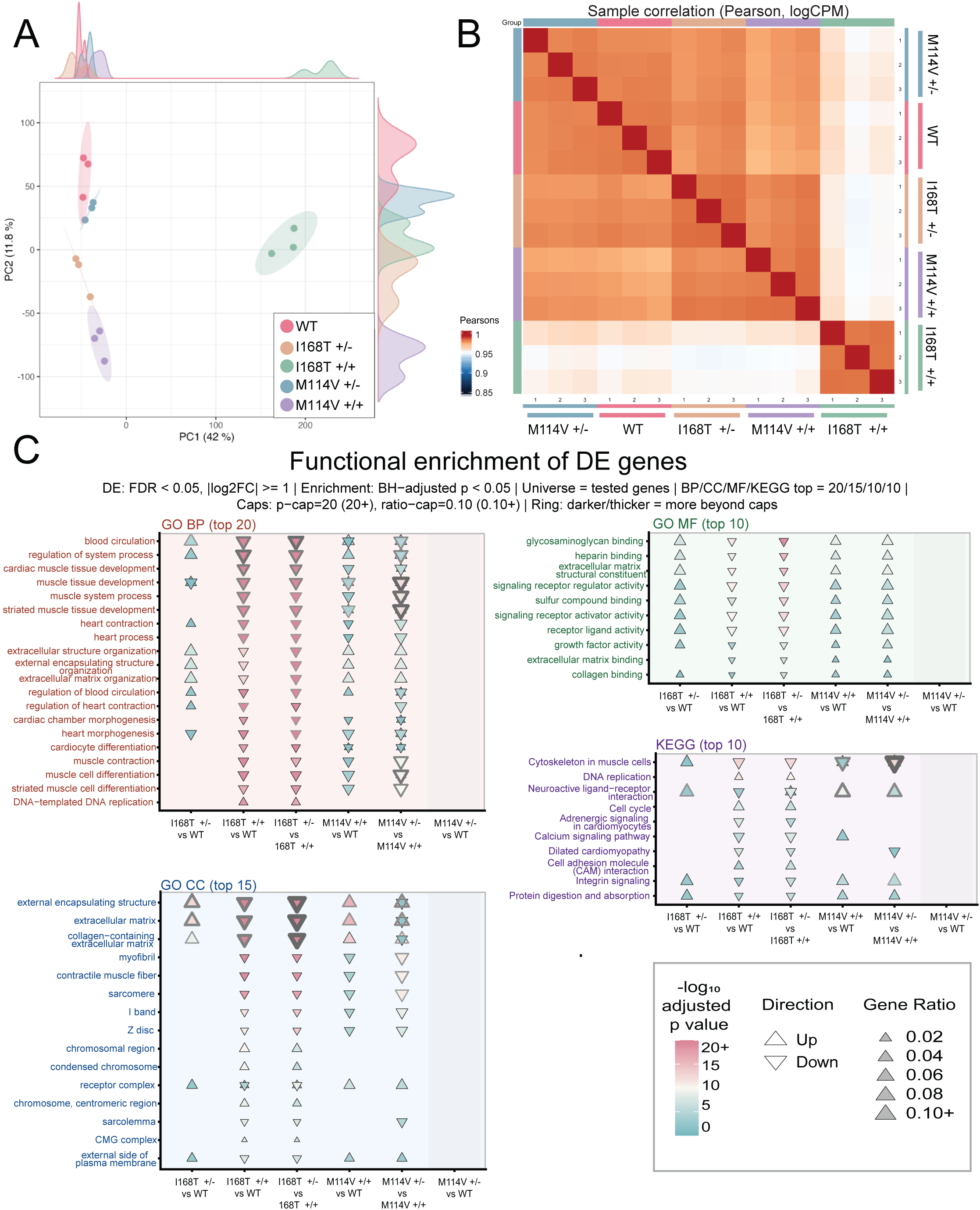
Identification of globally dysregulated pathways in PPA2-deficient cardiac organoids via RNA-sequencing. (A) Genotype specific clustering of cardiac organoids (COs) via principal components analysis (PCA). (B) Heatmap showing sample-to-sample Pearson correlations and clustering of COs of indicated PPA2 genotypes and WT. (C) Functional enrichment analysis of upregulated and downregulated differentially expressed genes (DEGs), analyzed separately for each individual comparison, using GO biological processes (BP), GO cellular component (CC), GO molecular function (MF), and Kyoto Encyclopedia of Genes and Genomes (KEGG) pathways.

### PPA2-deficient cardiac organoids show dysregulation in cardiac functional genes

We visualized global changes in the transcriptional landscape across PPA2-deficient COs with a differential expression plot and again confirmed that I168T +/+ COs have a markedly different expression profile compared to other genotypes, with a higher number of differentially expressed genes (Fig. 5A). To follow up on potential cardiac related transcriptional changes in our PPA2-deficient COs, we evaluated the differential expression of RNA-seq identified genes via qRT-PCR and selected genes across several domains: **cardiac functional** (Fig. 5B), **collagen-extracellular matrix** (Fig. 5C), and **cardiac transcriptional** (Fig. 5D).

**Fig. 5.**
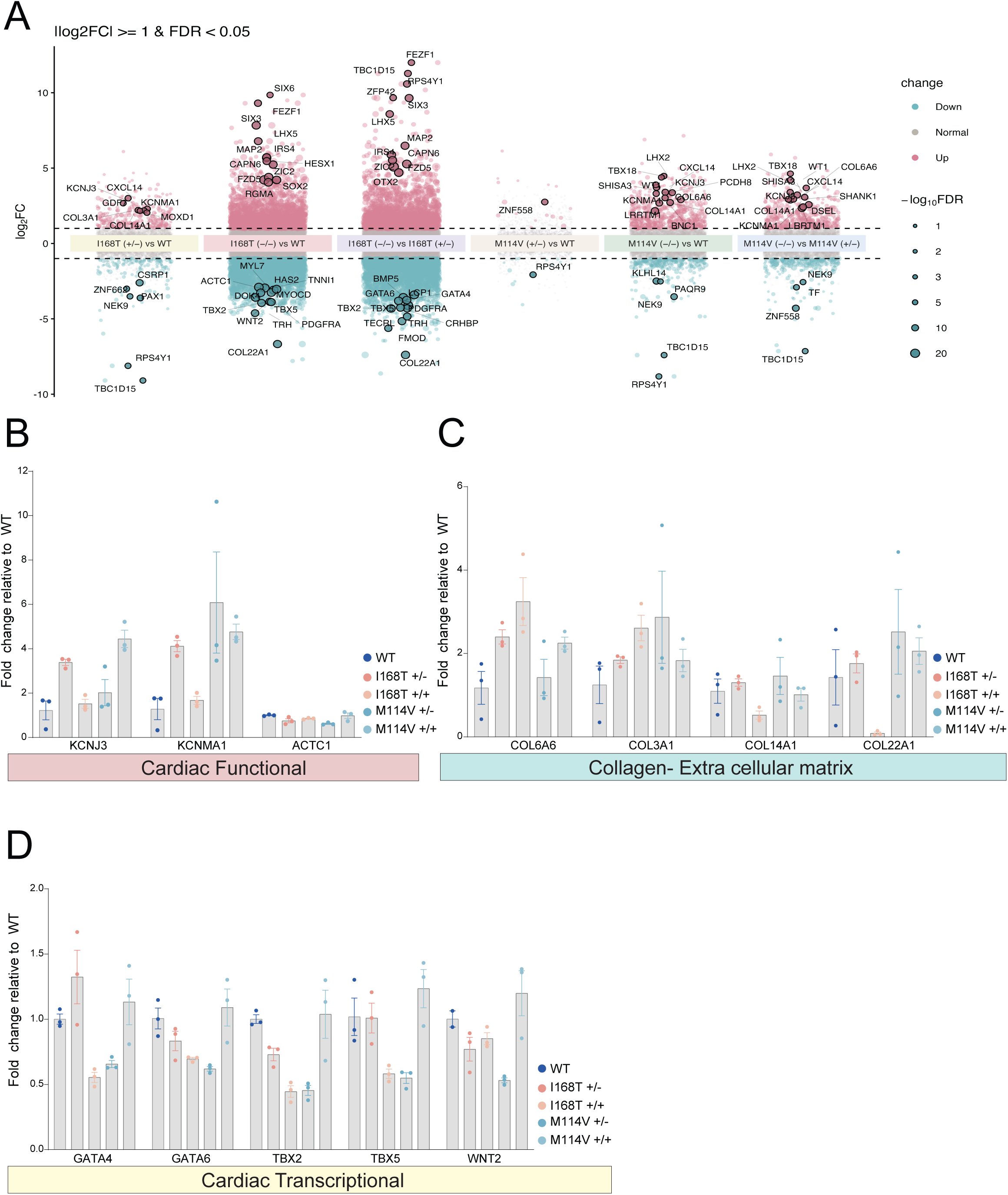
PPA2-deficient cardiac organoids show dysregulation in cardiomyocyte and cardiac fibroblast functional genes. (A) Differential expression plot demonstrating upregulated (pink) or downregulated (teal) genes in the indicated PPA2-genotype comparisons. Validation of gene expression via qRT-PCR of (B) cardiac functional genes (C) collagen-ECM related genes, and (D) cardiac transcriptional genes in PPA2 deficient COs relative to WT.

#### Alterations in cardiac functional genes

Across all genotypes, PPA2-deficient COs demonstrated upregulation of cardiac potassium channels (*KCNJ3* and *KCNMA1*), with the greatest upregulation in M114V COs, both heterozygous and homozygous (Fig. 5B). KCNJ channels regulate membrane potential and potassium homeostasis, mediating repolarization of cardiac action potentials (31). KCNMA1 can also contribute to membrane repolarization, however, it is also a Ca^2+^- and voltage-activated potassium channel of big-conductance (BK) that is critical for proper oxidative energy supply of cardiomyocytes. It prevents mitochondrial matrix Ca^2+^ overload and attenuates reactive oxygen species (ROS) production (32). Potassium homeostasis is a relevant candidate pathway for PPA2-related cardiac manifestations, as potassium is tightly regulated and critical for cardiac electrophysiological stability; potassium dysregulation can be a driving factor in the pathogenesis of many cardiovascular diseases, particularly arrhythmias (33). In addition to cardiac ion channels, all PPA2-deficient COs harbored a significant reduction in *ACTC1* expression, a gene encoding cardiac α-actin, a key structural and contractile sarcomeric protein in the thin filaments of heart muscle cells, indicating potential structural alterations (OMIM #102540) (Fig. 5B).

#### Alterations in collagen-extracellular matrix genes

Another shared signature across PPA2-deficient COs was aberrant expression of extracellular matrix and collagen related genes. Both I168T +/+ and M114V +/+ COs demonstrated an upregulation in *COL6A6* and *COL3A1* (Fig. 5C) expression. COL3A1, along with type I collagen, is a major component of the cardiac ECM, and in addition to providing structural and mechanical support to the heart, acts as a signaling conduit between myocardial cells (34). Interestingly, proteomics studies have revealed elevated collagens, including COL3A1, in ischemic and non-ischemic heart disease patients (35, 36).

Type VI collagen is a nonfibrillar collagen that is interspersed with types I and III collagen, forming a microfilament network that that organizes the fibrillar collagens and anchors them to the basement membrane (34). Collagen VI typically comprises three subunits α1, α2, and α3. In some contexts, α3-like chains, such as α6 (*COL6A6*), can substitute for α3, but show more restricted expression patterns (37). Collagen VI chain expression can be spatially regulated. For example, COL6A6 has been found to be elevated during fibrosis and is overexpressed in fibroblasts from heart explants of young children with dilated cardiomyopathy (38). These findings suggest that myofibroblasts and their complex interactions with the extracellular matrix may contribute to fibrosis in a collagen VI chain-specific manner and highlights a potential role for COL6A6 in disease associated fibrotic processes (37, 38).

I168T +/+ showed abnormal expression of additional ECM genes, including decreased expression of *COL14A1* and *COL22A1* (Fig. 5C). COL14A1 and COL22A1 are both fibril-associated collagens with interrupted helices (FACIT) family members that play important roles in establishing the cardiac interstitium, regulating cardiomyocyte growth, and controlling cardiac fibroblast survival and activation. Loss of collagen XXII has been shown to increase susceptibility to cardiovascular stress in animal models, and *COL22A1* expression is also enriched in a distinct population of activated cardiac fibroblasts in human cardiomyopathies (39–41).

Because the primary source for the synthesis and deposition of collagens is cardiac fibroblasts (CFs) (35), this expression profile supports further investigation of CF contributions to the cardiac manifestations of PPA2 deficiency.

#### Alterations in cardiac developmental genes

Another prominent signature in I168T +/+ COs was decreased expression of cardiac developmental regulators related to cardiomyocyte differentiation and cardiac development including *GATA4, GATA6, TBX2, TBX5, WNT2* (Fig. 5D). Wnt signaling is a critical pathway for many aspects of early cardiovascular development and precardiac mesoderm differentiation (42). Wnt mediated differentiation causes upregulation of additional transcription factors (*GATA4, GATA6, TBX2, TBX5)* which aids in proliferation, differentiation, cell migration, and cell polarity (42). Further work is warranted to evaluate how PPA2-deficiency contributes to alterations in the differentiation and cell composition of cardiac organoids, and how this could impact downstream phenotypes.

### Discovery of shared and distinct transcriptional signatures in PPA2-deficient COs

We next evaluated global transcriptional signatures that were shared both between PPA2-deficient COs and those transcriptional signatures that were detected exclusively in individual genotype-versus-WT comparisons. We generated a Venn diagram showing the overlap of differentially expressed genes across all four PPA2-deficient lines relative to WT (9 genes) (Fig. 6A&B) and those shared exclusively between the two homozygous lines relative to WT (239 genes) (Fig. 6A&C). In addition, we examined DEGs detected exclusively in the comparison of the I168T+/+ line with WT (3448 genes) (Fig. 6A&D) or the M114V +/+ line with WT (196 genes) (Fig. 6A&E).

**Fig. 6.**
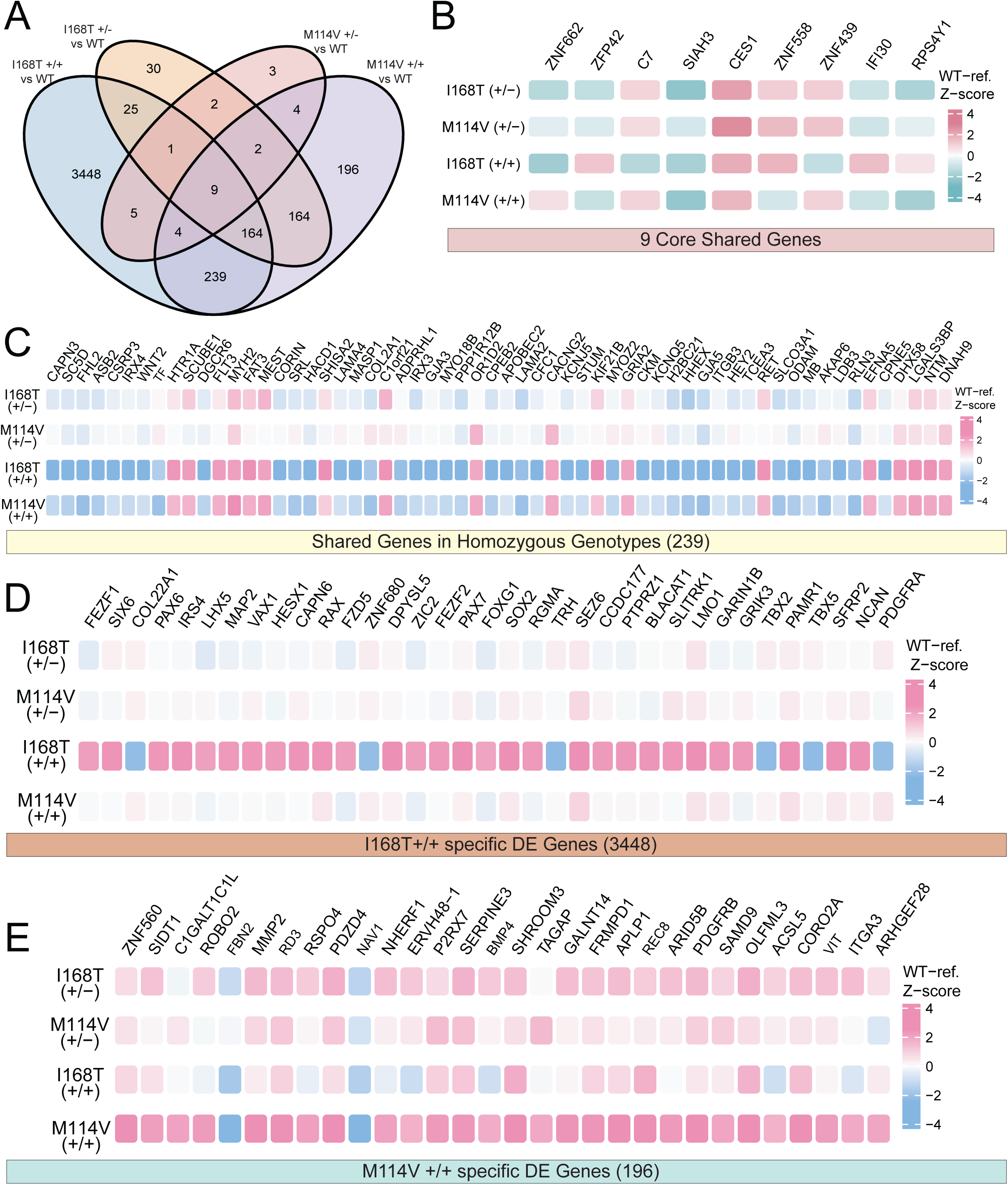
Discovery of shared and genotype specific signatures in PPA2-deficient cardiac organoids. (A) Venn diagram showing the overlap of differentially expressed genesidentified in comparisons of each PPA2-deficient line with WT. Heatmaps showing (B) the 9 DEGs shared across all four PPA2-variant-versus-WT comparisons, (C) the top 60 ranked genes from the 239 DEGs shared exclusively between the two homozygous comparisons, and the top-ranked genes unique to the (D) I168T +/+ versus WT comparison (35 of 3448 genes) or (E) M114V +/+ versus WT comparison (30 of 196 genes).

#### Alterations in shared genes

To identify genes differentially expressed in both homozygous PPA2 cardiac organoid lines, we ranked the 239 overlapping genes by direction of change, effect size and adjusted P value. We prioritized genes that changed in the same direction in both lines and showed larger effect sizes (Fig. 6A&C). We evaluated this gene set using functional enrichment analysis including GO biological processes (BP), GO cellular component (CC), GO molecular function (MF), Kyoto Encyclopedia of Genes and Genomes (KEGG) pathways, and Reactome pathways (Fig. S7B). Differentially expressed genes shared between I168T +/+ and M114V +/+ homozygous COs were enriched for annotations related to cardiac and muscle developmental programs, including muscle tissue development and cardiomyocyte differentiation (Fig. S7B). In addition, structural terms such as contractile muscle fiber, myofibril, and sarcomere further highlight contractile organization as a recurring transcriptional theme. Enrichment of ECM-related and receptor/signaling pathways indicates that both homozygous lines share a core remodeling program of the ECM and extracellular matrix associated signaling (Fig. S7B). Taken together, these findings indicate that, although genotype-specific effects are emerging, there is substantial overlap in transcriptional changes affecting cardiac development, contractile organization, and extracellular matrix biology across the homozygous PPA2-deficient models.

#### Transcriptional signatures in I168T +/+ differentially expressed gene set

Compared with the shared homozygous core of 239 genes, the 3448 I168T-specific differentially expressed genes define a much more extensive transcriptional program (Fig. 6D, S7C). When we evaluated functional enrichment across these 3448 genes, we discovered a gene expression program combining cardiac functional remodeling, extracellular matrix organization, calcium/ion-handling pathways, and DNA-binding transcription activator activity (Fig. S7C). The significantly higher number of genes and diverse pathways indicate that I168T +/+ COs exhibit a distinct genotype-biased transcriptional response.

#### Transcriptional signatures in M114V +/+ differentially expressed gene set

The 196 M114V +/+-specific DEGs showed fewer significantly enriched terms than the shared homozygous and I168T +/+-specific gene sets (Fig. 6A&E). (Fig. S7D). Although fewer enriched terms were detected, this gene set includes genes relevant to cardiac biology, such as *BMP4* (Bone morphogenetic protein 4; cardiac mesoderm formation), *PDGFRB* (Platelet-Derived Growth Factor Receptor Beta; myocardial regeneration), *EGR1 (*Early Growth Response-1; transcription factor induced by stress signals), and *ITGA3* (integrin alpha-3; cell-surface adhesion receptor that binds ECM components). Interestingly, EGR1 is known to induce collagen expression, and can also result in cardiac fibroblast apoptosis (38). In addition, overexpression of EGR1, like COL6A6, has been identified in fibroblasts of heart explants of patients less than 1 year of age with dilated cardiomyopathy (38). Together, these findings identify a smaller set of M114V +/+-specific DEGs, including genes associated with cardiac stress responses and remodeling.

## Discussion

We developed and characterized the first isogenic iPSC models harboring pathogenic patient-specific variants in *PPA2* to investigate cardiac-specific mitochondrial phenotypes in PPA2-deficiency. In doing so, we expand the understanding of PPA2-pathophysiology, showing changes in pyrophosphate metabolism, expression of mitochondrial fission and fusion regulators, OXPHOS assembly, and cardiac gene expression. Our comprehensive RNAseq profiling of PPA2-deficient cardiac organoids identifies candidate pathways for investigating the mechanisms contributing to PPA2-related cardiac disease.

In PPA2-deficient iPSCs, we demonstrated that pathogenic variants M114V and I168T significantly alter *PPA2* gene expression, protein abundance, and cellular pyrophosphate levels. We further identified mitochondrial phenotypes associated with PPA2 deficiency beyond pyrophosphate metabolism, showing a trend toward reduced mtDNA content, changes in mitochondrial transcripts and proteins, and altered expression of mitochondrial fission and fusion genes and proteins. In 2D CMs and 3D COs, we extended these analyses and identified model-dependent differences in the expression of mitochondrial transcripts and genes involved in mitochondrial fission and fusion.

Our data reveal several important features of PPA2 deficiency including: (1) distinct molecular responses in models harboring different PPA2 variants, (2) changes in mitochondrial dynamics regulators across differentiation states, and (3) altered expression of cardiac developmental and extracellular matrix genes in cardiac organoids.

### Genotype-phenotype

To date, approximately 93 affected individuals from 53 families have been reported with PPA2-deficiency (17). Pathogenic variants have been identified in exons 2-10 of *PPA2* and are most commonly missense variants in highly conserved residues, however, splice variants, deletions, and nonsense variants have also been reported (2, 17). Clinical genotype-phenotype relationships remain difficult to establish, and there is notable inter- and intrafamilial variability (17). In addition, PPA2 variants are difficult to classify based on ACMG/AMP guidelines. For example, M114V does not have high pathogenicity predictions *in silico*, but displays a functional reduction of enzyme activity (2), and we demonstrated marked changes in PPA2 expression and abundance, together with altered cellular PPi levels, in the M114V models.

Based on our data, we hypothesize that genotype-phenotype relationships are integral to understanding the pathogenesis and clinical heterogeneity of PPA2-related disease. Previous studies have demonstrated a range of residual PPA2 enzymatic activity associated with different patient variants, ranging from approximately 40–50% for some variants to as low as 5–10% for others (2). Consistent with this variability, we identified distinct molecular profiles in the I168T +/+ and M114V +/+ lines across multiple measured endpoints. Notably, several mitochondrial phenotypes were similarly altered in cells heterozygous for pathogenic *PPA2* variants, suggesting that heterozygous PPA2 variants can also be associated with substantial molecular changes. A recent population study reported an association between monoallelic pathogenic PPA2 variants and lower heart failure risk, motivating investigation of possible adaptive responses in heterozygous models (4). Most strikingly, we found that mitochondrial transcripts exhibited opposing patterns of expression, with significant downregulation in I168T+/+ iPSCs and significant upregulation in M114V+/+ iPSCs. Thus, despite initially appearing to produce comparable reductions in PPA2 expression and protein abundance, as well as increased PPi accumulation, the two homozygous models exhibit distinct downstream mitochondrial molecular responses.

RNAseq analysis further revealed contrasting transcriptional responses in the two homozygous PPA2-deficient organoid models. I168T+/+ COs exhibited a considerably broader transcriptional response, whereas M114V +/+ COs show more modest transcriptional changes. These data support further investigation of how PPA2 variant identity influences metabolic responses and the regulation of mitochondrial dynamics and quality control.

### Links between PPA2-dependent PPi metabolism and mitochondrial dynamics

Our findings also support a link between PPA2 deficiency and altered regulation of mitochondrial fission machinery. PPA2 has been implicated in MTFP1–DRP1–mediated fission signaling, which in turn regulates mitochondrial proliferation and mitophagy pathways (24). Mishra et al. reported that PPA2 promotes midzone fission associated with mitochondrial proliferation under basal conditions and peripheral fission associated with mitophagy following mitochondrial depolarization in cultured cells (24). Indeed, our model supports a connection between PPA2 deficiency and these mitochondrial regulatory processes, as PPA2-deficient iPSCs harbor reduced expression and abundance of DRP1 and MFF fission proteins and a trend toward reduced mtDNA content. In addition, PPA2-deficient CMs and COs have altered expression of fission related genes. Notably, an active-site mutation impairing PPA2 pyrophosphatase activity also attenuated fission-related responses in the Mishra study, supporting further investigation of the relationship between PPi hydrolysis and mitochondrial dynamics.

Cellular identity and maturation strongly influence fission/fusion balance; in CMs, a shift from mitochondrial fusion to fission appears to accompany the postnatal metabolic switch (28). Fission is also critical for cardiomyocyte maturation during the neonatal period, as mice deficient in Drp1 have disorganized myofibrils, reduced mitochondrial respiration, and abnormal postnatal cardiac function (28). The cellular and developmental regulation of these processes could help explain the model-dependent mitochondrial responses observed here and guide investigation of cardiac vulnerability in PPA2-deficiency.

### Cellular context matters

PPA2 deficiency had predominantly been investigated in patient-derived fibroblasts, cardiac biopsies, yeast, and purified recombinant enzyme studies. Yeast lacking PPA2 are viable, although unable to grow on respiratory carbon sources such as glycerol, acetate, or ethanol, and show distinct losses of their mitochondrial DNA (22, 23). In human tissue samples studied by Kennedy et al., respiratory chain enzyme activities varied from normal to moderately diminished in cardiac tissue and were normal in fibroblasts and skeletal muscle tissue (1). Studies of patient cell lines have reported normal PPA2 protein abundance in fibroblast mitochondria in some cases. In contrast, cardiac tissue from other patients showed reduced levels of PPA2, in addition to complex I subunits and the mitochondrial markers porin and citrate synthase, suggesting a potential reduction in mitochondrial content (1). These differences highlight the critical importance of cellular and experimental context in PPA2 deficiency. In the present work, we identified distinct mitochondrial phenotypes across experimental models, with iPSCs, CMs, and COs showing different profiles of mitochondrial transcripts, dynamics regulators, and OXPHOS complexes. Differences in differentiation conditions, metabolic selection, maturation, and cellular composition may each contribute to these model-dependent responses.

Our RNAseq investigations in COs provide invaluable insight into the downstream cellular pathways that are altered in response to PPA2 deficiency in cardiac cell types. Combined with our molecular and imaging data these findings lead us to hypothesize that the cardiac pathologies of PPA2 deficiency may arise from contributions of multiple cardiac cell types. Cardiomyocytes exhibit altered mitochondrial gene expression and organization, whereas RNA-seq analyses highlight changes in genes associated with cardiac development and extracellular matrix biology. Based on RNAseq profiles indicating transcriptional changes in cardiac ion channels, cardiac transcriptional networks, extracellular matrix genes, and stress response genes, we hypothesize that altered cardiomyocyte stress responses and electrical function, together with changes in fibroblast-mediated extracellular matrix regulation, could contribute to cardiac vulnerability in PPA2 deficiency.

Our RNAseq pathway analysis further revealed significant transcriptional changes involving genes associated with calcium signaling, heart contraction pathways, and cardiomyocyte differentiation and morphogenesis in PPA2 deficiency. Among the affected genes, we observed altered gene expression of several cardiac potassium channels, including *KCNJ3* and *KCNMA1*. These channels participate in regulation of membrane potential and potassium homeostasis, helping mediate repolarization of cardiac action potentials (31, 32). These findings are particularly relevant given that PPA2-related cardiac disease often presents with acute arrhythmic events. Arrythmias arise from disruptions in the coordinated propagation of electrical activation and recovery across cardiomyocytes, arising from abnormalities in automaticity, impulse initiation, conduction, or repolarization (43). These processes depend on coordinated ion-channel activity, Ca^2+^ homeostasis, and intracellular signaling. Arrhythmogenesis is not determined solely by the electrophysiological properties of individual cardiomyocytes but can also be influenced by tissue- and organ-level changes, including inflammation, fibrosis, and hypertrophic remodeling, with potential pro-arrhythmic consequences (43).

Our RNAseq GSEA analyses revealed enrichment of gene sets associated with cardiac extracellular matrix (ECM) remodeling including ECM receptor interactions, TGF-β signaling, and focal adhesions pathways (Fig S7A), supporting further investigation of a role for cardiac fibroblasts in the pathogenesis of PPA2 deficiency. Consistent with this finding, RNAseq identified altered expression of numerous collagen genes which are primarily synthesized and deposited by cardiac fibroblasts. We also observed enrichment of TGF-β signaling pathways, which promotes the transformation of fibroblasts to myofibroblasts (44). TGF-β not only plays an essential role in extracellular matrix remodeling, where it increases collagen deposits and the level of smooth muscle actin, but it is also crucial to differentiation and proliferation, cell mobility, and modulation of immune function (44).

Following cardiac injury, inflammatory cells migrate into the tissue and release cytokines including TGF-β, which binds to receptors on the surface of cardiac fibroblasts and activates signaling pathways that promote their differentiation into myofibroblasts. This transition is characterized by an increased transcription of genes encoding smooth muscle actin, vimentin, and the embryonic isoform of smooth muscle myosin heavy chain. A defining characteristic of myofibroblasts as compared to fibroblasts is an increase in focal adhesion proteins and a rise in collagen synthesis, which we see evidence for in our PPA2 deficient CO RNAseq datasets (44). Post injury, myofibroblasts migrate, produce cytokines, and enhance the inflammatory responses. Activation of fibroblasts can tip the balance, expanding the collagen network, causing fibrosis and extracellular matrix degradation (44). In summary, our data supports the investigation of non-cardiomyocyte contributions to both the acute and long-term cardiac manifestations in PPA2 deficiency.

### Conclusions

Taken together, our findings revealed both shared transcriptional themes and genotype-specific molecular signatures across PPA2-deficient models, suggesting that genotype–phenotype relationships may be important for understanding the pathogenesis and clinical heterogeneity of PPA2-related disease. Future studies are warranted to dissect the relationship between PPA2-dependent PPi metabolism, mitochondrial dynamics, and quality control, and to determine how these processes contribute to both acute and long-term effects of the disease. Furthermore, our findings highlight the potential relevance of multiple cardiac cell populations to PPA2-related pathology, including cardiomyocytes, cardiac fibroblasts, and endothelial cells. Our iPSC model provides the foundation for further investigating the contributions of these distinct cardiac cell populations.

There remain many unanswered questions related to PPA2-pathophysiology including how altered PPi metabolism is linked to mitochondrial dynamics and cardiac stress responses, how these relationships vary across cardiac cell types, and how they are influenced by PPA2 variant identity and zygosity.

Limitations of this study include that investigations utilizing directed differentiation of iPSCs grown in culture do not mimic the complex cellular organization of mature tissues nor the interplay of tissues and the environment, bulk organoid measurements cannot distinguish changes in cellular composition from changes in individual cells. However, this work establishes a human experimental platform for targeted mechanistic studies and complementary investigations in animal models.

Overall, our findings provide new insights into the cellular consequences of PPA2 deficiency, highlighting distinct mitochondrial and transcriptional responses across human cardiac models and establishing a foundation for investigating genotype-phenotype relationships, multicellular disease mechanisms, and therapeutic strategies.

## Materials and Methods

### Cell lines and cell culture conditions

Wildtype (WT) iPSC cells were obtained from Dr. William Pu (Harvard/Boston Children’s Hospital); the line is from the Personal Genome Project (PGP) cell line collection: PGP1/GM2333 edited to contain Cas9 as previously described (45), which is also commercially available from Coriell (GM233380). PPA2 edits were made as described below, and all lines were grown at standard culturing conditions of 37°C, 5% CO_2_. iPSC WT and PPA2-edited undifferentiated iPSC cells were maintained in Essential 8 Flex (E8) medium (Thermofisher A285850) on plates coated with vitronectin or Geltrex (Thermofisher A400457 & A4000046703). For routine passaging, cells were detached with StemPro Accutase (Thermofisher A1110501) and replated in E8 Flex containing CEPT cocktail (Bio-techne 7991). After 24 hours, media containing CEPT was replaced by E8 Flex for the remainder of experiment. Mycoplasma contamination was routinely monitored and not detected.

### CRISPR Base Editing

sgRNAs targeting exons 5 and 6 of the PPA2 gene were designed to perform the following edits: M114V and I168T (M114V: NM_176869.3(PPA2):c.340A>G (p.Met114Val); I168T: NM_176869.3(PPA2):c.503T>C (p.Ile168Thr). The guide sequences and base editor used are as follows: **M114V**: GGAGCCAATGAATCCCATTA-ABE8e; **I168T**: ATCAATAGGATCATTATCTC - ABE8e. WT iPSC cells were electroporated with Lonza P3 nucleofection buffer (Lonza V4XP-3032) containing guide RNA vectors (50pmol, 0.5uL), base editor mRNA (3ug, 1.5uL), and a puromycin selectable plasmid (Addgene 45561) EGFP-puro was a gift from Michael McVoy (Addgene plasmid # 45561 ; http://n2t.net/addgene:45561 ; RRID:Addgene_45561). 48 hours after vector transfection, cells were subjected to puromycin selection (0.5 µg/mL) for 48 hours. Following puromycin selection, cells were passaged to isolate single cell clones. Confluent colonies derived from single cell clones were collected via colony picking and expanded for DNA isolation and screening. DNA was prepared as per the manufacturer’s instructions using the Gentra Puregene Cell Kit (Qiagen 158043). The region surrounding the base editing target site was PCR amplified using Taq DNA Polymerase as described in the manufacturer’s protocol (Qiagen 201205). Exon 5: (Forward Primer: 5’ GATCTGGTGTTTCCTTTCCAAA 3’, Reverse Primer: 5’ ATTGGTTCTGAGGACATGTCAT 3’). Exon 6: (Forward Primer: 5’ CAACTGAGAGATGGAGGAAATA 3’, Reverse Primer: 5’ TTCTCTGTTATCAGTCCCTCCT 3’). PCR products were resolved on a 2% agarose gel. For genotype verification, post-PCR samples were cleaned up using ExoSAP-IT Express PCR Product Cleanup (Thermo Fisher Scientific 75001.200.UL) and samples were sent to the Sanger Sequencing Core (Integrated Genomics Center: Johns Hopkins University SOM). Clones containing both heterozygous edits (+/-) and homozygous edits (+/+) for the desired genotypes were identified (Fig. S1). For each genotype 1 heterozygous clone was maintained along with at least 3 independent homozygous clones. After testing PPA2 mRNA and protein levels in each clone, and revealing no significant differences across clones, we moved forward with M114V clones 3 (+/-) and clone 24 (+/+), I168T clone 1 (+/-) and clone 3 (+/+) (Fig. S1-S3). The characterization of additional clones can be seen in the supplementary material (Fig. S1-S3).

### iPSC Differentiation into Cardiomyocytes and Cardiac Organoids

#### Cardiomyocytes (2D)

iPSC WT and PPA2-deficient cardiomyocytes (CMs) were differentiated as described by Cho et al. (46). Briefly, iPSCs were seeded on Geltrex in 6-well, 12-well, or 24-well tissue culture plates in E8 Flex medium. At approximately 50-70% confluency, which began day 0 of CM differentiation, cells were treated with 4 µM CHIR-99021 (Cell Signaling Technologies) in RPMI Glutamax (Thermofisher 61870127) supplemented with B27 Supplement minus insulin (B27-) (Thermofisher A1895601) for 48 hours. On day 2, cells were placed into RPMI-B27- with 2 µM CHIR-99021 for 24 hours, followed by 48 hours of 5 µM IWR-1-endo (Stem Cell Technologies 72562) on day 3. On day 5, cells were placed in B27- for 48 hours and subsequently cultured in RPMI Glutamax supplemented with B27 Supplement without vitamin A (B27+) (Thermofisher 12587010) until collected. After beating was achieved, cells were transiently cultured in a selection media containing no glucose, supplemented with 5mM sodium lactate (Sigma L7022) for 48-96 hours. If passaging was required, cardiomyocytes were dissociated with 0.05% trypsin EDTA (Gibco 15400-054) and replated onto geltrex coated plates or chamber slides for imaging in B27+ containing 20% fetal bovine serum (Gibco A52567-01) and transient CEPT.

#### Cardiac Organoids (3D)

iPSC WT and PPA2-deficient cardiac organoids (COs) were differentiated similar to Prondzynski et al., 2024 and Lewis-Israeli et al. (47, 48). Briefly, iPSCs were seeded at 2,000 cells/well into Corning(R) Costar(R) ultra-low attachment 96-well plates (Millipore Sigma CLS7007). Plates were spun down at 200g for 5 minutes. Overnight culture allowed for the spontaneous assembly of iPSCs into embryoid bodies (EBs). On EB day 4, which began day 0 of CO differentiation, media changes followed the same timeline as above using 4 µM CHIR-99021, 2 µM CHIR-99021, and 5 µM IWR-1-endo. The medias for CO differentiation were supplemented with 0.25% geltrex. On day 5, cells were placed in B27- for 48 hours and subsequently cultured in B27+ until collected at approximately 15-20 days of culture. Beginning on day 1 of differentiation, EBs were placed on a rotator in the incubator. If replating was required, COs were dissociated as described in Lewis-Israeli et al., 2021 (48). Briefly, COs were gently removed from the 96-well plate and placed into a 1.7 mL tube with trypsin and manually disrupted via pipetting. Tubes were left at 37°C until COs dissociated into single cell suspensions. Subsequently, CO suspensions were spun down at 200g for 5 minutes, and replated as a monolayer in B27+ containing 20% FBS and CEPT cocktail.

#### PPi Light Evaluation of PPi Levels

Cellular inorganic pyrophosphate (PPi) was measured using the PPiLight™ Inorganic Pyrophosphate Assay (Lonza, LT07-610). Cell pellets of 1×10^6^ to 3×10^6^ cells were lysed in 50 mM Tris-HCl, pH 8.0, containing 0.1% Triton X-100 (100 µL per cell pellet), incubated on ice for 15 min with intermittent vortexing, and centrifuged to clarify at 15,000 × g for 10 min at 4°C. Supernatants were then heated at 65°C for 5 min. Samples and sodium pyrophosphate standards were loaded in duplicate (30 µL per well) into white 96-well plates. Equal volumes of the kit’s converting and detection reagents were mixed, and 60 µL of this mixture was added to each well. Plates were incubated at room temperature for 10 min before luminescence was measured. PPi concentrations were determined from the standard curve and normalized to sample protein concentration, measured using a BCA and reported as umol PPi per µg protein.

### RT-PCR and Quantitative RT-PCR

For RNA extraction, a cell pellet >3×10^6^, or collected COs (>16, or 2+ columns of a 96 well plate), were resuspended in 500µL of TRIZOL (Thermofisher 15596018) and stored at -80°C until extraction. COs in TRIZOL were additionally manually disrupted via a homogenizer and incubated on ice for 30 mins. COs used for RNA sequencing were placed into TRI Reagent (Zymo R2050-1-200). RNA was extracted from samples in TRIZOL using the RNeasy Plus Kit (Qiagen 74134) according to the manufacturer’s instructions. If required, cDNA was synthesized from extracted RNA using the iScript cDNA Synthesis Kit (BioRad 1708891), according to the manufacturer’s suggested protocol, using 1µg of RNA. cDNA was used at a dilution 1:10 in RNase free diH_2_0. PCR validation of cell type specific markers was performed for iPSC-CMs and iPSC-COs using primers for corresponding marker genes. PCRs were run under standard conditions, adjusted for primer annealing temperatures, and products were resolved on 2% agarose gels with ethidium bromide. For quantitative RT-PCR, 12µL reactions were made using the SsoAdvanced Universal SYBR Green Supermix (Bio-Rad 1725271) and included: 2.4µL of cDNA as well as each respective forward and reverse gene-specific primers. On each plate, each sample-primer reaction pair was plated in triplicate per run. Each plate included two internal controls: both a no reverse-transcriptase control (No-RT) for each cDNA sample, and no template controls (No-Template) for each primer pair. Reaction conditions for qRT-PCR were as follows: 2 min at 95°C, followed by 40 two-temperature cycles of 5 s at 95°C and 30 s at 60°C. Changes in expression were calculated using the ΔΔCT method.

### Immunofluorescence

For immunofluorescence, cells were plated onto Geltrex coated 18 mm glass coverslips (VWR, cat.no. 48380046), ibidi chamber slides (8 chamber (80841) or 12 chamber (81201)), or glass imaging dishes with a 35 mm culture dish, no. 1.5 coverslip, and a 14 mm glass diameter (MatTek P35G-1.5-14-C). For 2D cultures, at the indicated timepoints, cells were fixed in 4% paraformaldehyde (EMS 157-4) for 30 minutes. Cells were permeabilized in 0.5% Triton-X100 for 5 minutes, washed, and blocked in 2.5% donkey serum for 1 hour. Following, cells were incubated in 2.5% donkey serum containing primary antibody(s) for 3 hours. Subsequently, coverslips were incubated in 2.5% donkey serum containing secondary antibody for 30 minutes and concurrently nuclei were stained with DAPI solution (Invitrogen, R37606). After final washing steps, coverslips were mounted onto glass slides with ProLong Glass Antifade Mountant (Invitrogen P36980). Mounted coverslips were allowed to dry for at least 24 hours prior to imaging. For chamber slides, chambers were removed, and a glass coverslip was mounted using Prolong Glass reagent. Cells were imaged using a Leica SP8 confocal microscope and a Leica THUNDER widefield deconvolution fluorescence microscope, equipped with a Leica K8 Scientific CMOS camera, an LED8 solid-state light source, and a 63X (1.4 N.A.) oil immersion objective.

### Mitochondrial Morphology

Cells of indicated type and genotype were subjected to immunofluorescence staining using antibodies for TOM20 (Santa Cruz Biotechnology sc-17764), and imaged using a Leica SP8 confocal microscope.

### Whole Cell Lysis Extraction

Whole cell lysis was performed on an aliquot of >3×10^6^ cells or collected COs (>16, or 2 columns of a 96 well plate), after collection the cells were centrifuged for 4 min at 1200 rpm. The cell pellet was washed twice with ice-cold PBS and re-centrifuged to pellet cells. Cells were lysed with RIPA lysis buffer (1% (v/v) Triton X-100, 20 mm HEPES–KOH, pH 7.4, 50 mm NaCl, 1 mm EDTA, 2.5 mm MgCl_2_, 0.1% (w/v) SDS) spiked with 1 mm PMSF for 1 hour at 4°C on a rotator. Lysate was centrifuged for 30 min at 21,000g at 4°C to remove insoluble material. The supernatant was collected into a new tube, and protein content was quantified using a bichichronic acid (BCA) assay (Pierce 23225). Aliquots of desired protein content were made for immunoblotting and stored at -80°C.

### Immunoblotting

Aliquots of whole cell extracts were thawed on ice, from -80°C storage, and to each sample, XT Sample Buffer (BioRad 1610791) and Reducing Agent (BioRad 1610792) were added. Samples were resolved on Criterion XT 12% Bis-Tris gels (BioRad 3450117) in XT MOPS Running buffer (BioRad 1610788) or 4-12% Bis-Tris gels (BioRad 3450123) in XT MES Running buffer (BioRad 1610789) based on protein targets. Proteins were transferred to Immuno-Blot PVDF (BioRad1620177) membranes using a liquid transfer system at 100 V for 1 hour in Tris-Glycine transfer buffer containing methanol (BioRad 1610771). For chromogenic/colorimetric blots the WesternBreeze Chromogenic Kit (Thermofisher Scientific Mouse: WB7103, Rabbit: WB7105), anti-rabbit or anti-mouse kit was used, which contains blocking solutions, wash buffers, secondary antibodies, and a chromogenic solution. Following transfer, PVDF membranes were blocked with the blocking solution provided by WesternBreeze Chromogenic Kit as described in the manufacturer’s instructions for 30 minutes at room temperature or at 4°C if longer with rocking. Membranes were briefly washed with antibody wash solution from the WesternBreeze kit and incubated with primary antibody made in WesternBreeze blocking solution overnight at 4°C with rocking. Following three 10 minute washes with antibody wash solution at room temperature, chromogenic secondary antibodies were added (WesternBreeze either anti-mouse or anti-rabbit) and incubated for 1 hour at room temperature. The reaction was allowed to continue until chromogenic bands were visualized, and the reaction was stopped by washing the membranes with diH_2_O. Images were captured using a ChemiDocMP (Biorad) Band quantification was performed using ImageJ and protein expression values were normalized to loading controls.

### Antibodies

Antibodies against the following proteins were used for immunoblotting: β-actin (Life Technologies M4302), LC3 A/B antibody (Cell Signaling Technologies 4108), SDHA (Abcam 14715), PPA2 (Invitrogen #PA5-56816), MTCO1 (CIV Thermofisher #459600), Mitochondrial Dynamics Antibody Sampler Kit II (Cell Signaling #74792: containing TOM20 (D8T4N) #42406, OPA1 (D6U6N) #80471 DRP1 (D6C7) #8570, Phosphor-DRP1 (Ser616) (D9A1) #4494, Phospho-DRP1 (Ser637) (D3A4) #6319, MFF (E5W4M) #84580, Mitofusin-1 (D6E2S) #14739, Mitofusin-2 (D1E9) #11925). The following antibodies were used for immunofluorescence staining of cell type-specific markers in cardiomyocytes and cardiac organoids: Troponin T (Epredia MS-295-P1) and α-Actinin (Clone EA-53, Sigma Aldrich A7811). An antibody against TOM20 (Santa Cruz Biotechnology sc-17764), was used for immunofluorescence staining of mitochondria. Antibodies against the following proteins were used for Blue Native Page: NDUFB8 (CI, Thermofisher 459210), SDHB (CII, Thermofisher 459230), MTCO1 (CIV Thermofisher 459600), and OxPhos Human WB antibody cocktail (Thermofisher 458199). For visualization, Western Breeze Chromogenic detection kit (α-mouse, Thermofisher WB7103) was used.

### 1D Blue Native Page

One-dimensional blue native polyacrylamide gel electrophoresis (BN-PAGE) was carried out as previously described in (49–51). Briefly, 1×10^6^ cell pellets were solubilized for 20-30 minutes on ice in sample buffer cocktail containing native page sample buffer (Thermofisher BN2003) with a digitonin-protein ratio of 8g/g. Extracts were clarified by a 25 minute centrifugation at 20,000*xg* at 4°C and analyzed by 1D BN-PAGE.

### RNA Sequencing

RNA sequencing was performed in triplicate on three biological replicates representing an independent collection from a large cardiac organoid differentiation cohort (>16 organoids per condition) for indicated genotypes. RNA was isolated for all samples on the same date and time to mitigate batch effects. RNA-seq was performed using BioState AI’s RNAseq pipeline. Whole transcriptome library preparation, Illumina sequencing (Illumina NovaSeq X Plus), and analyses were all performed by Biostate AI (Houston, TX). In brief, RNA concentration and purity were measured via the Qubit Fluorometer. rRNA was depleted using Biostate AI’s proprietary technology. The remaining RNA was reverse transcribed into cDNA, and each sample was barcoded using Biostate AI’s proprietary BIRT technology (Barcode-Integrated Reverse Transcription). Library preparation was performed using TruSeq system dual index primers (8bp i5 and i7) and adapters (ACACTCTTTCCCTACACGACGCTCTTCCGATCT-insert-AGATCGGAAGAGCACACGTCTGAACTCCAGTCAC). Sequencing was performed with the Illumina NovaSeq X Plus platform using the paired-end 150 method (151+8+8+151). Raw sequencing data was demultiplexed of the barcodes and indexes. Adapters, low quality reads (Q30), and short reads (<20 bp) were removed. For RNAseq analysis, the raw base calling files were first converted to the FASTQ format and then each of the samples were demultiplexed based on their barcodes, using a Biostate AI in-house demultiplexing module. Quality control of the sequencing read data was performed using FastQC v0.11.9 and a compiled summary of pre- and post-alignment reports was generated using MultiQC v1.14. The adapter contaminants and low-quality bases were trimmed and filtered from the raw sequencing data with Cutadapt 4.2. The filtered reads were aligned to the reference genome (GRCh38) using HISAT2. The gene-level expression was quantified across the genome using featureCounts, producing a counts matrix ready for differential gene expression and other downstream analyses. Gene annotation was performed using gencode.v46.basic.annotation.gtf. The RNA-sequencing data generated for this study are available from the first or corresponding author upon reasonable request; the complete dataset will be deposited in a public repository upon publication.

### RNA Sequencing Analysis

Gene-level read counts provided by BioState AI were analyzed in R version 4.5.2. Counts were normalized using the trimmed mean of M-values (TMM) method in edgeR v4.6.3 and converted to log₂ counts per million (log₂CPM; prior count = 1) for principal component analysis (PCA) and sample-to-sample Pearson correlation analysis. Genes were centered and scaled to unit variance before PCA. Lowly expressed genes were removed using filterByExpr, and differential expression analysis was performed using limma-voom (limma v3.64.3) (52). Comparisons were made between each mutant genotype and WT, and between homozygous and heterozygous samples within each variant. P-values were adjusted using the Benjamini–Hochberg (BH) method separately for each comparison. Genes with an adjusted P-value < 0.05 and |log₂ fold change| ≥ 1 were considered differentially expressed. Venn diagrams were used to identify shared DEGs and DEGs unique to each comparison. For heatmaps of selected gene sets, expression values were calculated by subtracting the mean WT log₂CPM from each sample’s log₂CPM and dividing by the standard deviation across all samples. These values were then averaged within each genotype.

Ensembl IDs were converted to Entrez IDs using org.Hs.eg.db v3.21.0. GO and KEGG over-representation analyses were performed separately for upregulated and downregulated DEGs using clusterProfiler v4.16.0 (53), with mapped genes included in differential expression testing as the background. The P-value and q-value cutoffs were both set to 0.05. Selected Venn-defined gene subsets were analyzed for GO and KEGG enrichment using clusterProfiler and for Reactome enrichment using ReactomePA v1.52.0 (54). For these subset analyses, mapped genes in the input log₂CPM matrix were used as the background, with P-value and q-value cutoffs of 0.05 and 0.20, respectively. Enrichment results were restricted to BH-adjusted P-values < 0.05; terms displayed in the subset enrichment plots were also required to contain at least five input genes.

Gene set enrichment analysis (GSEA) was performed using clusterProfiler and human KEGG/KEGG Legacy gene sets from the MSigDB v2025.1.Hs C2 collection, obtained through msigdbr v25.1.1. For each comparison, all tested genes with mapped Entrez IDs were ranked by decreasing log₂ fold change. Log₂ fold changes were averaged when multiple Ensembl IDs mapped to the same Entrez ID. Gene sets containing 10–500 genes were tested, and those with a BH-adjusted P-value < 0.05 were considered significantly enriched.

### Data Analysis

All experiments were performed in triplicate, at a minimum, with at least three biological replicates for each genotype and cell type, which were defined as separate differentiations, unless otherwise noted. Graphical presentation and statistical analyses of non-RNA-seq experiments were performed using GraphPad Prism version 11.2.0. Between-group comparisons for these experiments were performed using unpaired t-tests, error bars represent standard error of the mean.

## Acknowledgments

We gratefully acknowledge all the laboratory members of Biostate AI for their contributions to this study through our academic collaboration, including sample processing, library preparation, RNA sequencing, and data analysis. We thank the other members of the Vernon and Hamacher-Brady laboratories for their helpful discussions, technical assistance, and support throughout this study. Their contributions helped make this work possible.

## Author contributions

Conceptualization, OSC, SZ, GN, AH-B, HJV; Methodology, OSC, SZ, AP, WC, GN, AH-B, HJV; Formal Analysis, OSC, SZ; Investigation, OSC, GN, AH-B, HJV; Data Curation, OSC, SZ; Writing – Original Draft, OSC, HJV; Writing – Review & Editing, OSC, SZ, AP, WC, GN, AH-B, HJV; Supervision, GN, AH-B, HJV; Funding Acquisition, OSC, GN, AH-B, HJV.

## Funding and additional information

Research reported in this publication was supported by a Hartwell Foundation Postdoctoral Fellowship awarded to Olivia Sniezek-Carney and Hilary Vernon.

