## Supplemental Figures for "Human iPSC-derived cardiomyocytes and cardiac organoids uncover distinct mitochondrial pathologies in PPA2 deficiency"

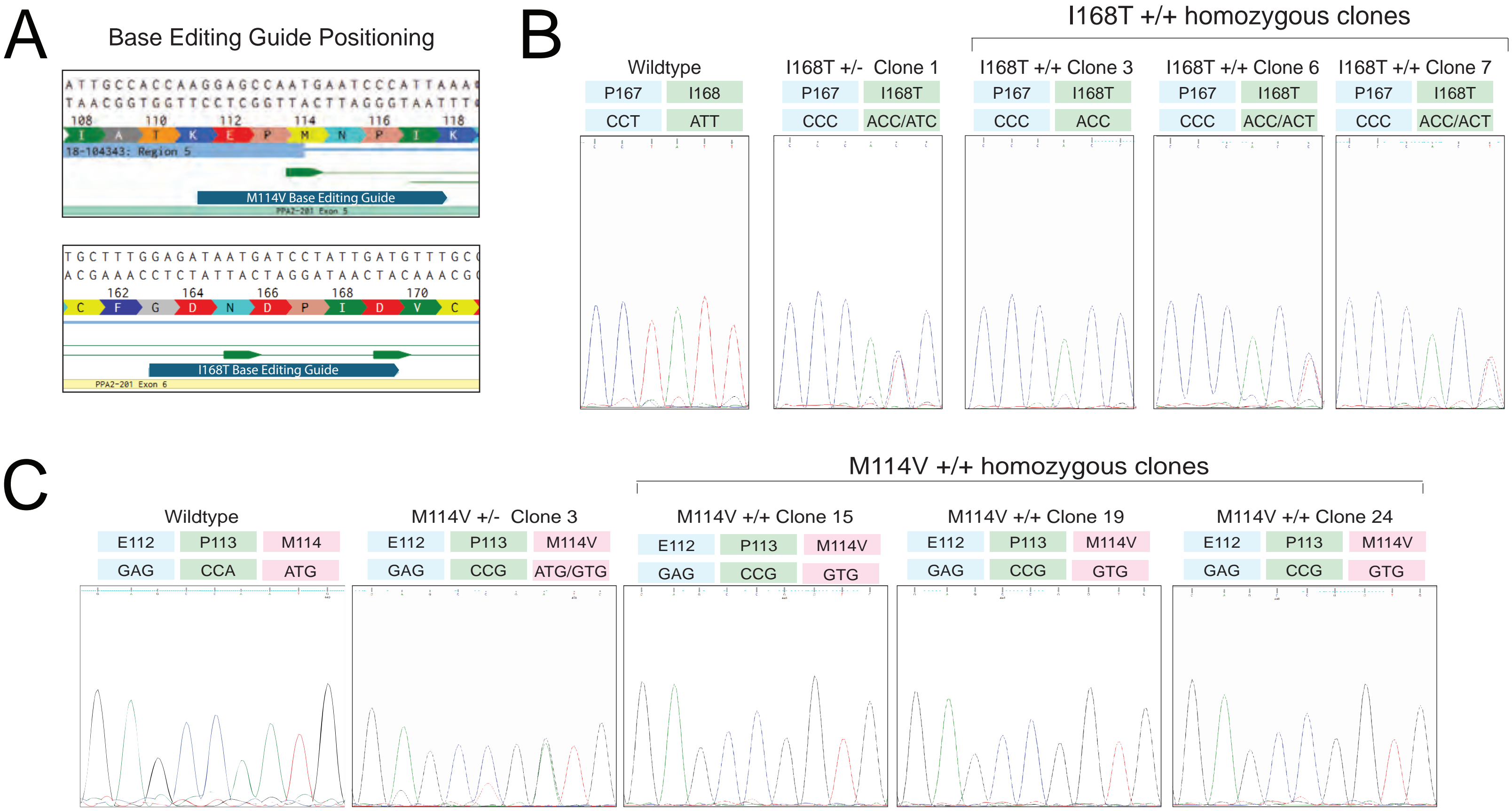


**Fig. S1. Generation and Sanger sequencing of novel PPA2-deficient iPSC models.** (A) Two single guide RNAs used for the CRISPR base editing are reported (B) Editing confirmation with Sanger sequencing for I168T +/- and I168T +/+ clones. (C) Editing confirmation with Sanger sequencing for M114V +/- and M114V +/+ clones.

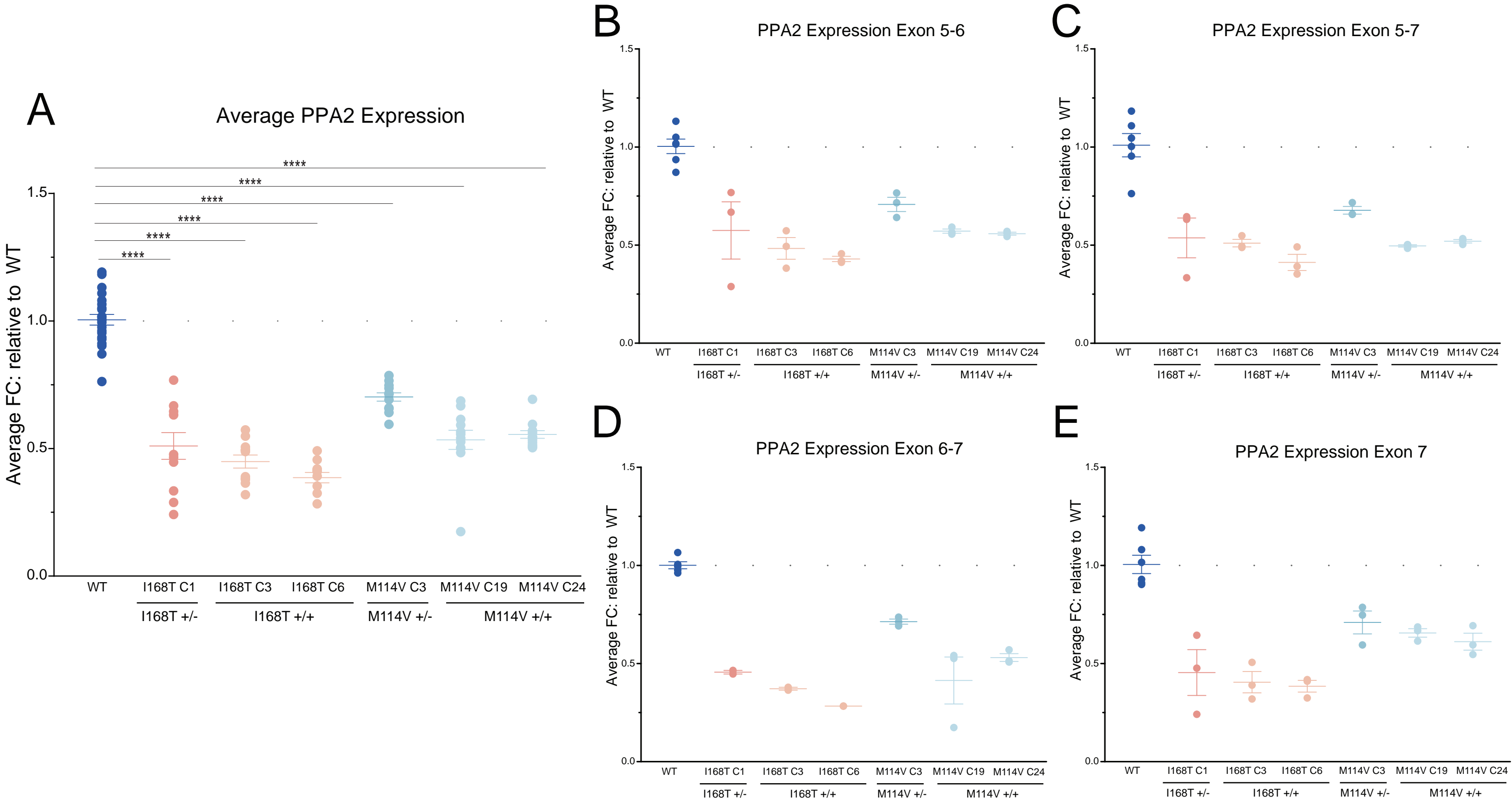



**Fig. S2. PPA2 gene expression across PPA2-deficient iPSC lines and clones.** (A) qRT-PCR of mRNA extracted from undifferentiated (UD) WT and PPA2-deficient iPSCs, averaging primers tiling along exons 5-7 of the PPA2 cDNA. PPA2 expression for individual targets (B) exon 5-6, (C) exon 5-7, (D) exon 6-7, and (E) exon 7 for indicated PPA2 genotypes. Significant differences are indicated; *≤0.05, **≤0.005, ***≤0.0005, and ****≤0.00005.

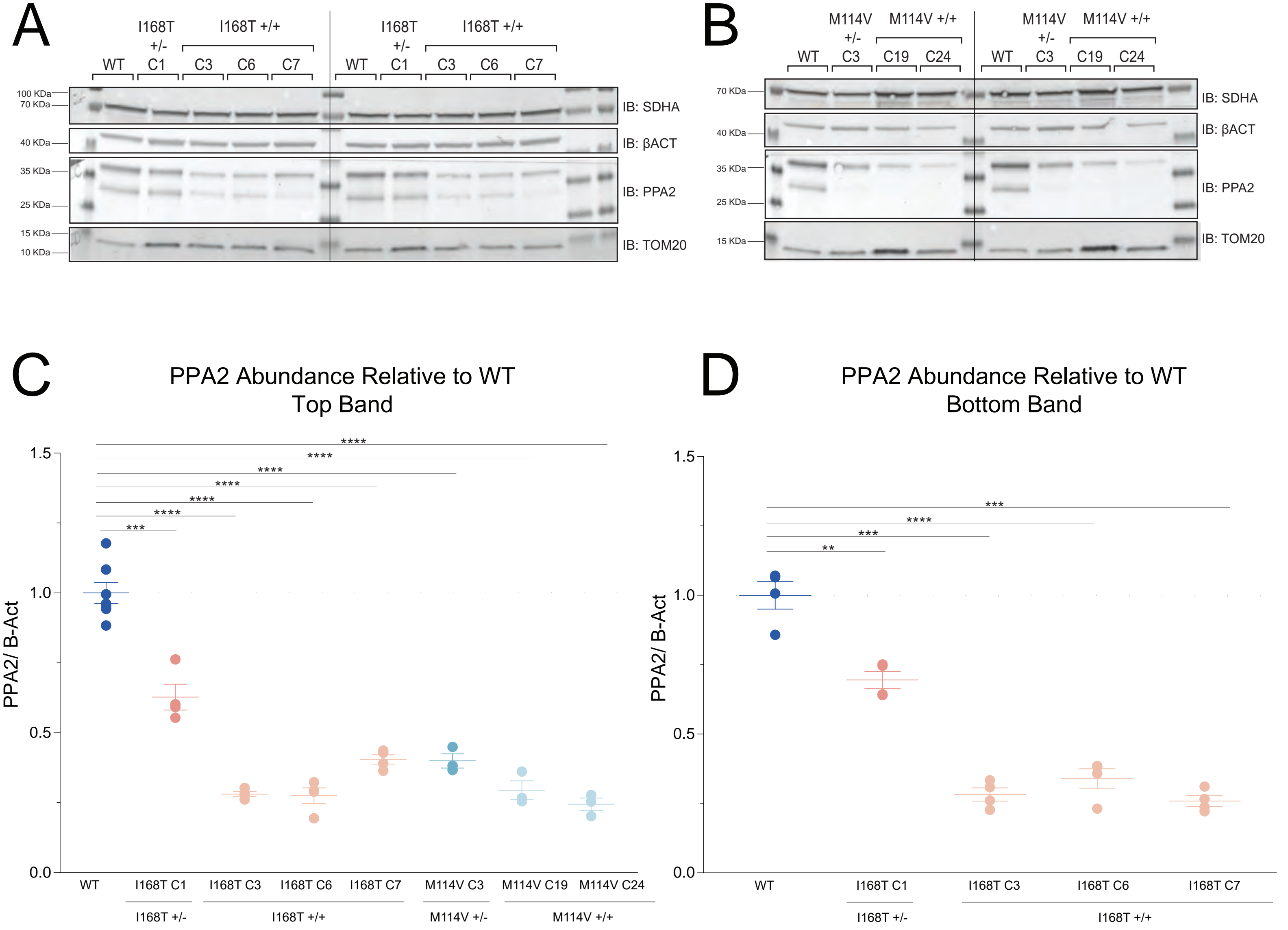



**Fig. S3. PPA2 protein abundance across PPA2-deficient iPSC lines and clones.** (A-B) Whole cell lysate (60 μg) of indicated cell lines were immunoblotted for PPA2, SDHA, TOM20, and β-ACTIN as loading control. (C-D) The abundance of immunoblotted PPA2 was measured, normalized to β-ACTIN as loading control, and plotted relative to WT levels. Significant differences are indicated; *≤0.05, **≤0.005, ***≤0.0005, and ****≤0.00005.

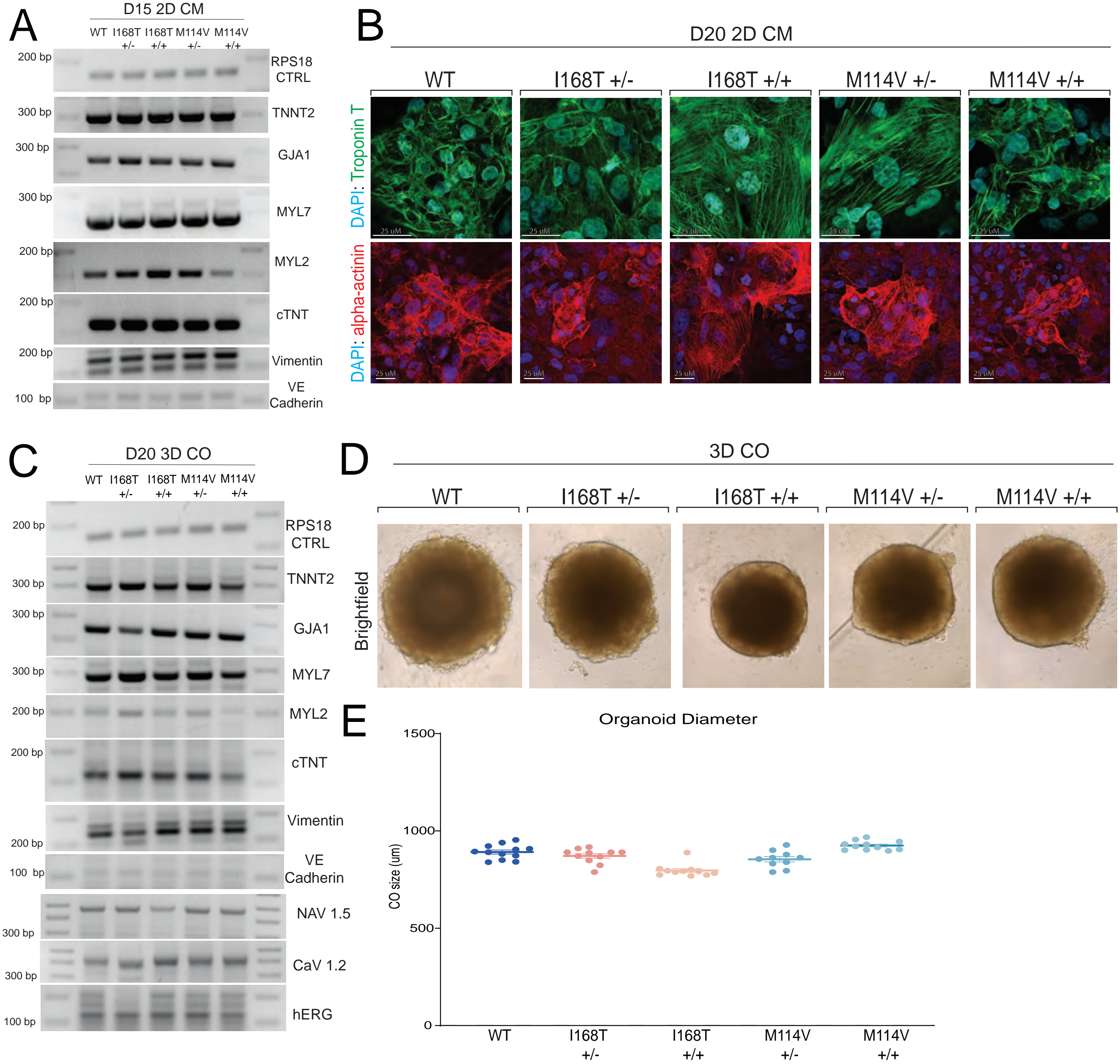



**Fig. S4. Validation of iPSC derived CMs and COs.** (A) RT-PCR for indicated cell type specific marker gene expression in CMs. (B) Differentiation of iPSCs into cardiomyocytes (CMs) was verified via immunofluorescence for specified lineage markers. Shown are representative images for each cell type and genotype. Scale bar, 25 µm. (C) RT-PCR for indicated cell type specific marker gene expression in COs. (D) Differentiation and assembly of iPSCs into cardiac organoids (COs) was observed via brightfield microscopy. Shown are representative images for each genotype. (E) Quantification of organoid size (diameter) is measured and reported in microns (µm) for each indicated genotype.

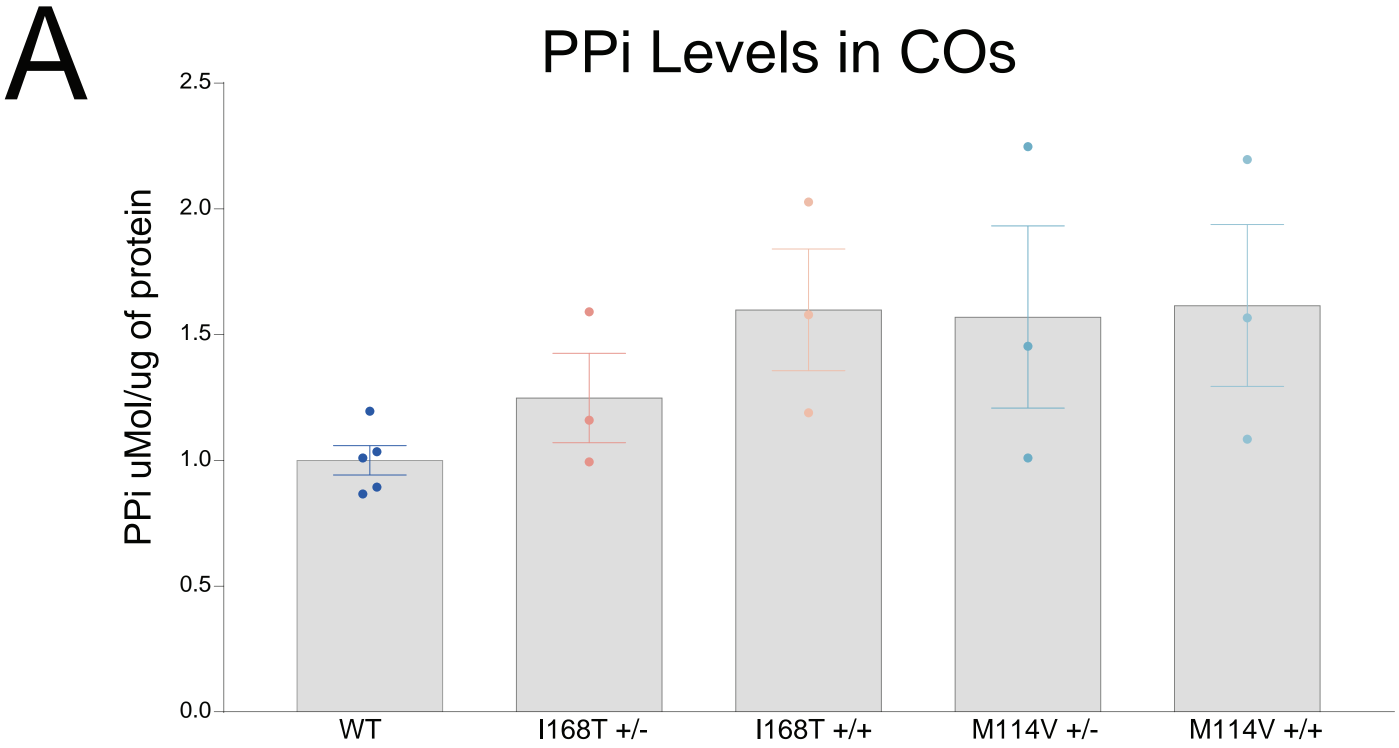


**Fig. S5. Validation of PPi levels in COs.** (A) 1x10^6 cells from COs of indicated cell lines were lysed and PPi levels were evaluated using PPiLight assay, PPi levels represent PPi uMol/ ug of total protein and are plotted relative to WT levels.

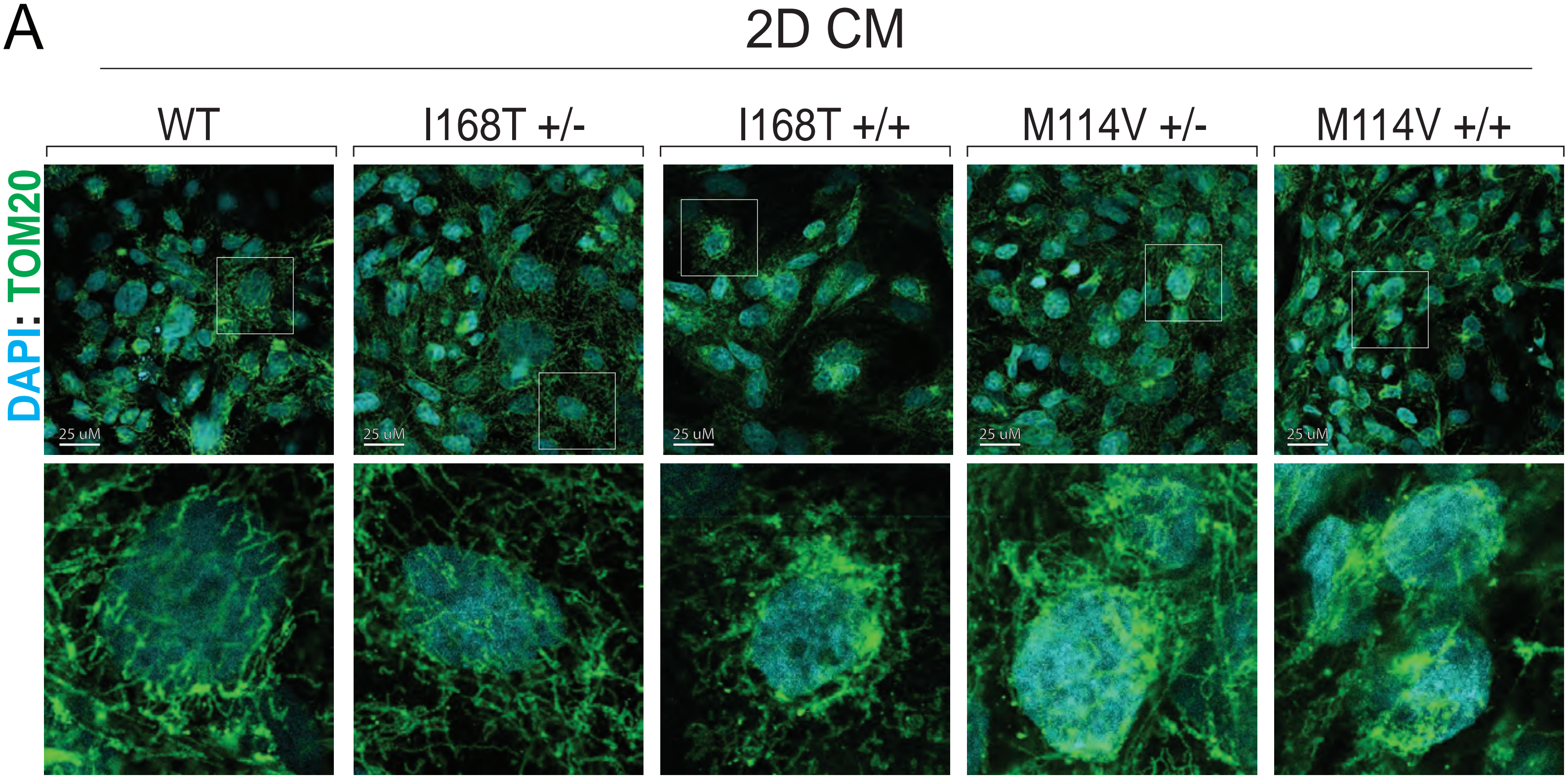



**Fig. S6. PPA2 CMs have abnormal mitochondrial morphology.** (A) Representative immunofluorescence images of WT and PPA2-deficient CM TOM20 stained mitochondria (upper panel) and regions defined by the white boxes in the upper panel (lower panel). Scale bars, 25 µm.

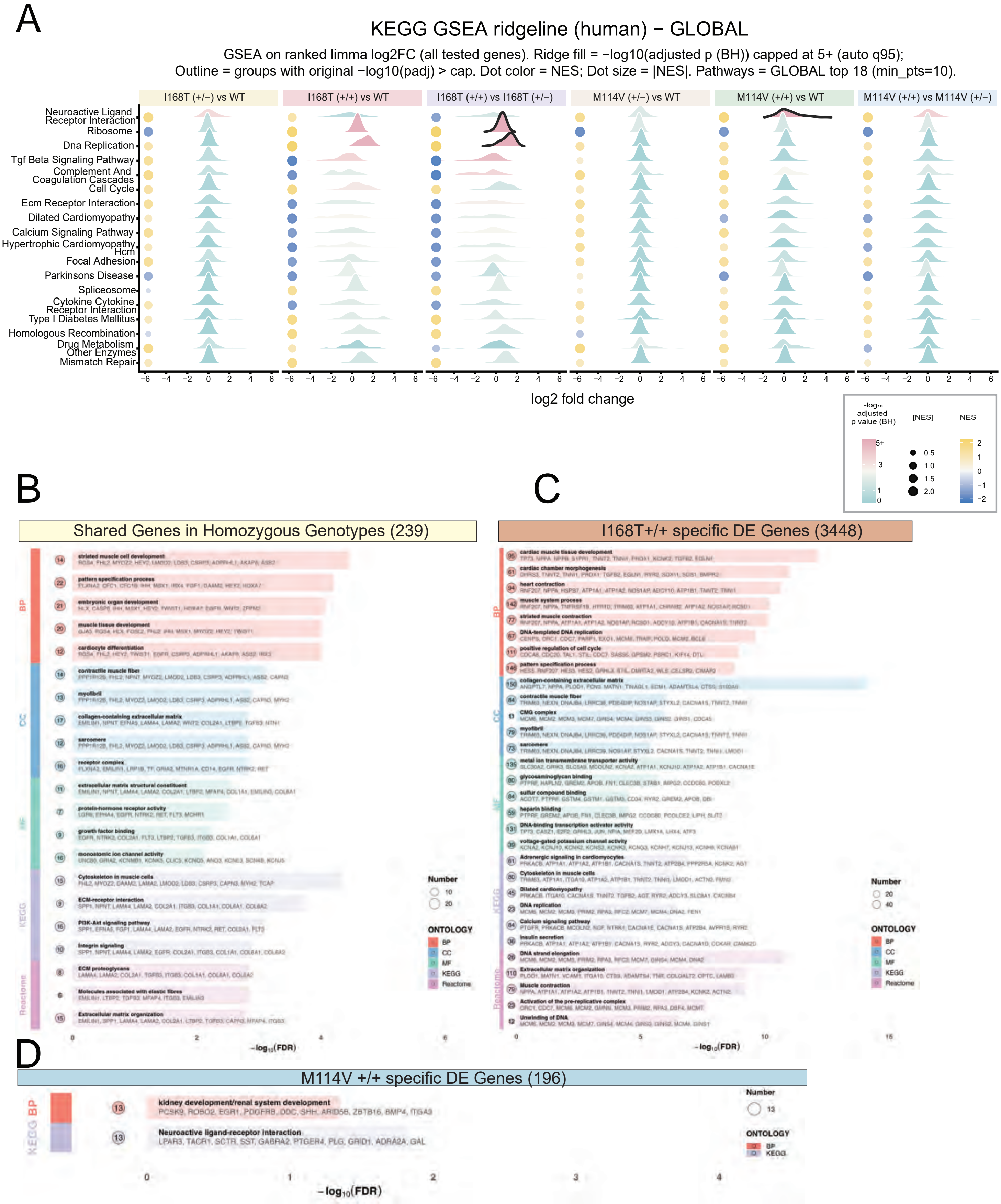


**Fig. S7. Pathway analysis of shared and genotype specific signatures in PPA2-deficient cardiac organoids. (**A) KEGG Gene Set Enrichment Analysis (GSEA) using all tested genes ranked by $\log_2$ fold change for the indicated comparisons. Functional enrichment analysis using GO biological processes (BP), GO cellular component (CC), GO molecular function (MF), Kyoto Encyclopedia of Genes and Genomes (KEGG) pathways, and Reactome for differentially expressed genes (B) shared between both homozygous lines, (C) specific to I168T +/+, and (D) specific to M114V +/+ genotypes.
